# Carnitine dioxygenase enables dietary and metabolic flexibility

**DOI:** 10.64898/2026.12.07.771931

**Authors:** Victor Girard, Sebastian Sorge, Giovanni Merici, Andrew Bailey, Cyrille Alexandre, Anqi Huang, Riccardo Percudani, Alex P. Gould

## Abstract

Choline deficiency impairs membrane phosphatidylcholine synthesis, causing severe pathologies in humans and many other animals. Nevertheless, certain insects are able to thrive on choline-containing or choline-deficient diets. In the latter case, dietary carnitine becomes essential but it is not clear how it is metabolized or which enzymes are involved. Here, we identify a three-step metabolic pathway in *Drosophila* that catabolizes L-carnitine into 2-methylcholine, in turn generating phosphatidyl-2-methylcholine analogues of phosphatidylcholines that support rapid growth and development. The long-sought initial enzyme in the pathway, Inflexitarian (Iflex), is a predicted 2-oxoglutarate-dependent carnitine dioxygenase upregulated and required in fat body tissue specifically during choline scarcity. Iflex evolved via gene duplication within the large Dipteran suborder Cyclorrhapha and is homologous to human BBOX1, an enzyme converting γ-butyrobetaine into L-carnitine. A tyrosine-to-phenylalanine substitution in the substrate-binding pocket of Iflex, however, reduces steric hindrance and may promote L-carnitine as a reactant instead of a product. Together, these findings reveal the molecular architecture of a flexitarian adaptation critical for rapid growth and development across a variable dietary niche. They also challenge long-standing assumptions about insect carnitine metabolism and reveal that 2-methylcholine can functionally replace choline in membrane phospholipids, not only in insects but also in human cells.

## Introduction

Choline is a quaternary ammonium compound (QAC) important for the survival and health of humans and many other animals^1–3^. It is an essential micronutrient that must be obtained from the diet, even though limited amounts can be *de novo* synthesized from phospholipids^3^. There are many inborn errors of choline metabolism, presenting as a wide range of severe clinical diseases including muscular and neuromuscular dysfunctions, retinal degeneration and liver disease^2,3^. During pregnancy, the dietary requirement for choline is particularly high, with large-scale studies suggesting that gestational choline insufficiency is extremely common in most if not all countries^4,5^. Severe dietary deficit is associated with a range of serious developmental pathologies of the fetal nervous system, heart and diaphragm^2,3^. Choline has multiple metabolic functions, acting as a precursor for the synthesis of *S*-adenosyl methionine, acetylcholine and phosphatidylcholines (PCs)^2,3^.

PCs are major eukaryotic membrane phospholipids that incorporate choline within their polar headgroup^6^. They are critical for the functions of cell membranes and a wide range of other phospholipid-dependent cellular processes^7^. PCs can be synthesized via two routes: methylation of phosphatidylethanolamines (PEs) or condensation of diacylglyerols (DAGs) with cytidine-5’-diphosphocholine (CDP-choline). In the first pathway, phosphatidylethanolamine N-methyltransferase (PEMT) catalyzes three sequential methylations of PEs to produce PCs^8^. PEMT is present in many but not all animals and its activity is primarily restricted to the liver, accounting for ∼30% of hepatic PC production in rodents^9^. Thus, most PC synthesis in mammals and other animals is via the second route, the CDP-choline branch of the Kennedy pathway^10^. This is a three-step pathway in which free choline is phosphorylated by choline kinases, converted to CDP-choline (CDP-Cho) via CTP:phosphocholine cytidylyltransferases (PCYT1A and PCYT1B), and then transferred to DAG by choline phosphotransferases (CEPT1 and CHPT1)^11,12^. Loss-of-function mutations in Kennedy pathway genes cause several inherited diseases in humans and knockouts in mice result in early embryonic lethality, highlighting that PC synthesis is essential for development and survival^13–15^.

The proportions of PCs, PEs and other phospholipids in membranes are important determinants of their physicochemical properties such as fluidity, curvature and protein interactions^2,3^. Imbalances in phospholipids can induce ER stress responses and are associated with many diseases including metabolic dysfunction-associated steatotic liver disease (MASLD), neonatal respiratory distress syndrome and muscular dystrophy^7,9,16^. For example, the PC/PE ratio is decreased in MASLD patients and also in *Pemt* knockout mice fed a choline-deficient diet and this is associated with steatohepatitis and liver failure^7^. Dietary choline deficiency alone is known to decrease the hepatic PC/PE ratio and to upregulate liver expression of PEMT, presumably to increase PC synthesis from PEs rather than from choline^8,17^. Under these conditions, PEMT is essential to prevent liver failure due to loss of membrane integrity^18^. It remains unclear, however, whether there are additional compensatory metabolic changes that might also ameliorate the harmful effects of dietary or genetic choline deficiency.

The fruit fly, *Drosophila melanogaster*, is a powerful model for investigating the interactions between nutritional and genetic factors. Historically, diets composed of chemically pure components (holidic diets) were used to determine the roles of individual nutrients in *Drosophila*^19–24^. In this way, it was determined that choline is an essential dietary component for *Drosophila* survival^20,25^. Unlike humans and other mammals, *Drosophila* and many other insects are unable to compensate for dietary choline deficiency by synthesizing PC from PE as they lack a functional *PEMT* gene^26^. Here, we show that *Drosophila* can nevertheless survive without dietary choline via an adaptive metabolic change during development. Leveraging a holidic diet recently optimized for growth and development^27^, we use genetic manipulations, lipidomics and molecular docking approaches to show that choline deficiency induces a 2-oxoglutarate (α-ketoglutarate) dependent dioxygenase essential for development and survival on a choline-free diet. We then show in molecular detail how this enzyme evolved and how it functions to compensate for the lack of PCs on a choline-deficient diet. We also demonstrate that human glioblastoma cells can adapt to choline deficiency in a similar way as *Drosophila* indicating broad relevance beyond insects.

## Results

### HolFast sustains a PC/PE ratio comparable to a yeast-based diet

The holidic diet HolFast is fat-free but *Drosophila* reared on it produce abundant fatty acids via *de novo* synthesis^27^. Lipidomics reveals that larvae of a control inbred strain (*w^1118^ iso31*)^28^ raised on HolFast have PC and PE amounts, fatty-acyl chain compositions and molar ratios similar to those reared on a standard yeast-glucose-cornmeal diet (STD)^28^ (**Extended Figures 1A-1D**). This similarity encompasses PCs and PEs with saturated and monounsaturated fatty-acyl chains although polyunsaturated fatty-acyl chains, which are exclusively diet derived, are present as expected in STD but not HolFast larvae (**Extended Figure 1A**). Importantly, the absence of dietary polyunsaturated fatty acids does not compromise growth, development or survival^22,27^. These dietary comparisons indicate that the PC/PE balance is tightly regulated and that HolFast is an appropriate holidic diet for investigating phospholipid metabolism.

**Figure 1:**
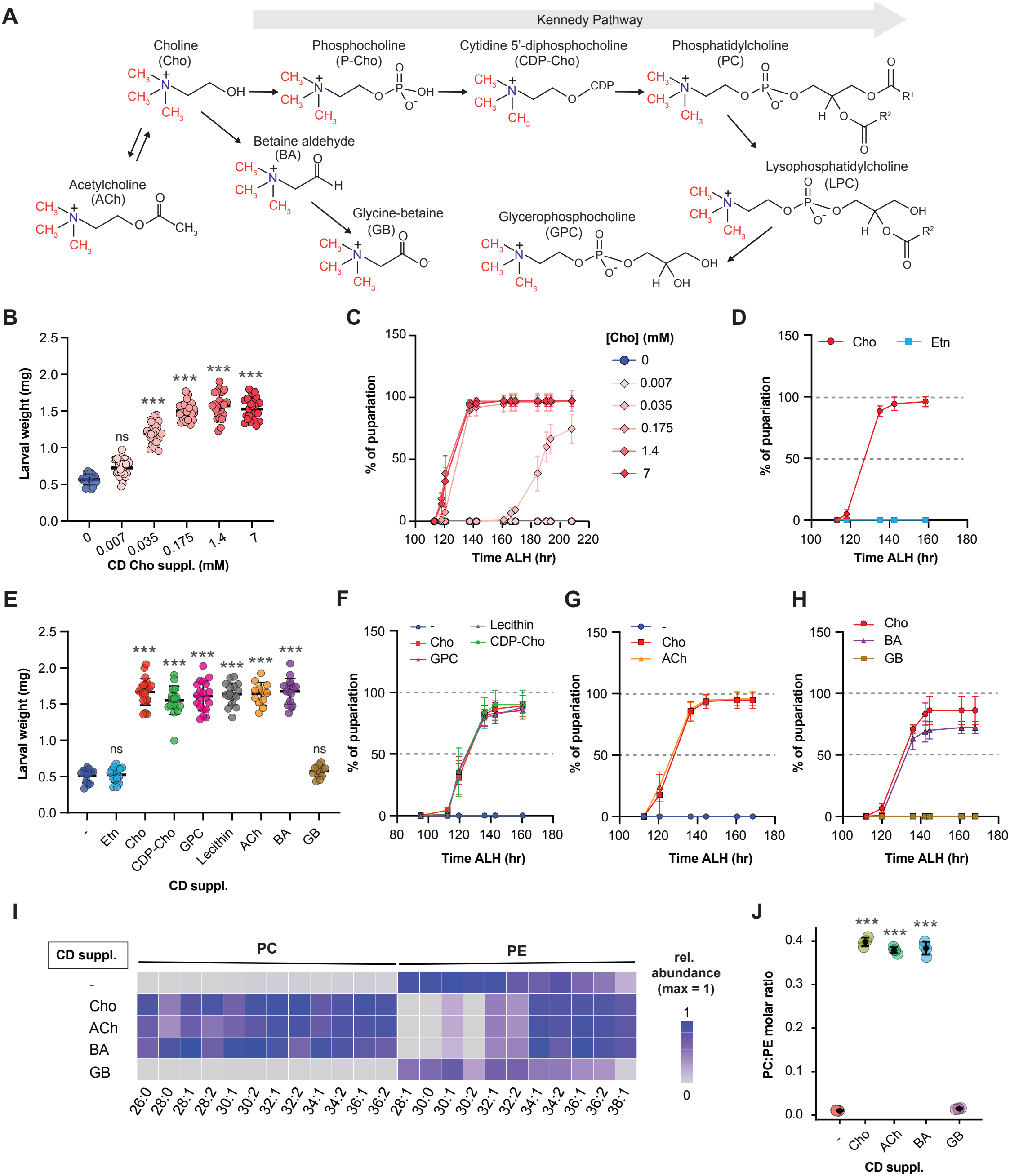
Dietary choline is essential for *Drosophila* growth and pupariation. **A.** Schematic overview of the major choline metabolic pathways, including phosphatidylcholine (PC) synthesis via the Kennedy pathway, acetylcholine (ACh) synthesis, and sequential oxidation to betaine aldehyde (BA) and glycine betaine (GB). **B.** Body weight of late third-instar larvae reared on a choline-deficient diet supplemented with increasing amounts of choline from 0 mM to 7 mM. Black horizontal bars indicate the mean and error bars are ± 1SD. Each data point represents the mean of a group of 3 larvae. *** corresponds to p < 0.001 by one-way ANOVA, followed by Dunnett’s test versus the control (0 mM). **C.** Pupariation rates and times of larvae reared on choline-deficient diet supplemented with increasing amounts of choline from 0 mM to 7 mM. **D.** Pupariation rates and times of larvae reared on a choline-deficient diet supplemented with ethanolamine (Etn). **E.** Body weight of late third-instar larvae reared on a choline-deficient diet supplemented with ethanolamine (Etn), a natural phosphatidylcholine (PC; lecithin) mixture, PC synthesis intermediates: glycerophosphocholine (GPC) and cytidine 5′-diphosphocholine (CDP-Cho), acetylcholine (ACh), or the choline oxidation products betaine aldehyde (BA) and glycine betaine (GB). Bars represent mean ± SD and each data point represents the mean of a group of 3 larvae. Statistics were performed on the mean of three independent experiments. *** corresponds to p < 0.001 by one-way ANOVA, followed by Dunnett’s test vs. CD. **F-H**. Pupariation rates of larvae reared on a choline-deficient diet with the indicated supplement: PC synthesis intermediates (**F**), acetylcholine (ACh) (**G**), or choline oxidation products, betaine aldehyde (BA) and glycine betaine (GB) (**H**). **I**. Heatmap of the relative abundance of phosphatidylcholine (PC) and phosphatidylethanolamine (PE) species in larvae reared on a choline-deficient diet supplemented with choline (Cho), acetylcholine (ACh), betaine aldehyde (BA) or glycine betaine (GB). For each lipid species, abundances were normalized to the maximum observed value for that species (scale: 0–1). Data represent the mean of four biological replicates. **J.** Molar PC-to-PE ratio in extracts from third-instar larvae reared on the indicated diets. Bars represent mean ± SD and each data point represents one biological replicate (n = 4). *** corresponds to p < 0.001 by one-way ANOVA, followed by Dunnett’s test vs. CD.

### Dietary choline or other QACs are essential for growth, development and PC synthesis

HolFast does not contain the PE precursor ethanolamine, but it does contain the PC precursor choline (**Figure 1A**). In agreement with early studies^20,25^, larvae reared on a HolFast dropout diet lacking choline (choline-deficient diet; CD) grew poorly and died before reaching pupariation, indicating that this micronutrient is essential (**Figures 1B** and **1C**). CD add-back experiments defined 0.175 mM as the minimum concentration of choline necessary to sustain the same pace of larval growth as regular HolFast (**Figures 1B** and **1C**). A five-fold lower choline concentration (0.035 mM) enabled survival until adulthood, but growth was significantly decreased and pupariation delayed by more than two days (**Figures 1B** and **1C**). Unlike choline, ethanolamine added back to CD was unable to support development, indicating that a PE headgroup precursor cannot functionally substitute for the lack of its PC counterpart (**Figure 1D**). Ubiquitous RNAi knockdowns of genes encoding orthologues of the human Kennedy pathway enzymes PCYT1A and CHPT1 (*Pcyt1* and *bbc* respectively), strongly compromised larval growth and were lethal prior to pupariation (**Extended Figures 1E-1G**). These experiments demonstrate that at least one of the essential roles of dietary choline during development is to be incorporated into PCs via the Kennedy pathway.

The findings thus far raise the question as to whether other quaternary ammonium compounds (QACs) could substitute for dietary choline (**Figure 1A**). In support of this, lecithin (a natural mix of phospholipids), glycerophosphocholine (GPC) or CDP-Choline were all able to rescue pupariation on CD as efficiently as free choline (**Figures 1E** and **1F**). Beyond its functions as a precursor for PC synthesis, choline can be acetylated to produce the neurotransmitter acetylcholine (ACh) or oxidized to produce betaine aldehyde (BA) and the methyl-group donor glycine-betaine (GB) (**Figure 1A**). We found that CD supplementation with ACh or BA efficiently rescued larval growth and pupariation but GB did not (**Figures 1E, 1G** and **1H**). Interestingly, the enzymatic reactions oxidizing choline to BA and to GB are both thought to be irreversible in mammals^3^ but our results suggest that choline can be regenerated from BA in *Drosophila*. In line with this, supplementation of CD with BA or ACh but not with GB, efficiently restored PC synthesis and the PC/PE molar ratio (**Figures 1I** and **1J**). Hence, several but not all QACs can substitute for dietary choline in PC synthesis.

### Human and plant PE(A)MT enzymes rescue *Drosophila* development on a choline-deficient diet

In plants, nematodes and plasmodia, phosphoethanolamine is converted into phosphocholine via phosphoethanolamine-N-methyltransferases (PEAMTs) whereas in mammals, bacteria and fungi PEs are transformed into PCs via phosphatidylethanolamine N-methyltransferases (PEMTs) (**Figure 2A**). *Drosophila* lacks recognizable orthologs of both enzymes^26^ and thus requires dietary choline in order to make PCs. Using the GAL4/UAS system^29^, we were able to generate *Drosophila* expressing Hemagglutinin (HA) tagged PEMT from *Homo sapiens* or *Agrobacterium tumefaciens* and PEAMT from *Plasmodium falciparum* or *Arabidopsis thaliana* (**Figure 2B**). On complete HolFast medium, ubiquitous expression (with *tub-GAL4*) of either one of these four enzymes was compatible with normal larval growth and development to pupariation, indicating minimal or no toxicity (**Figures 2C-2H**).

**Figure 2:**
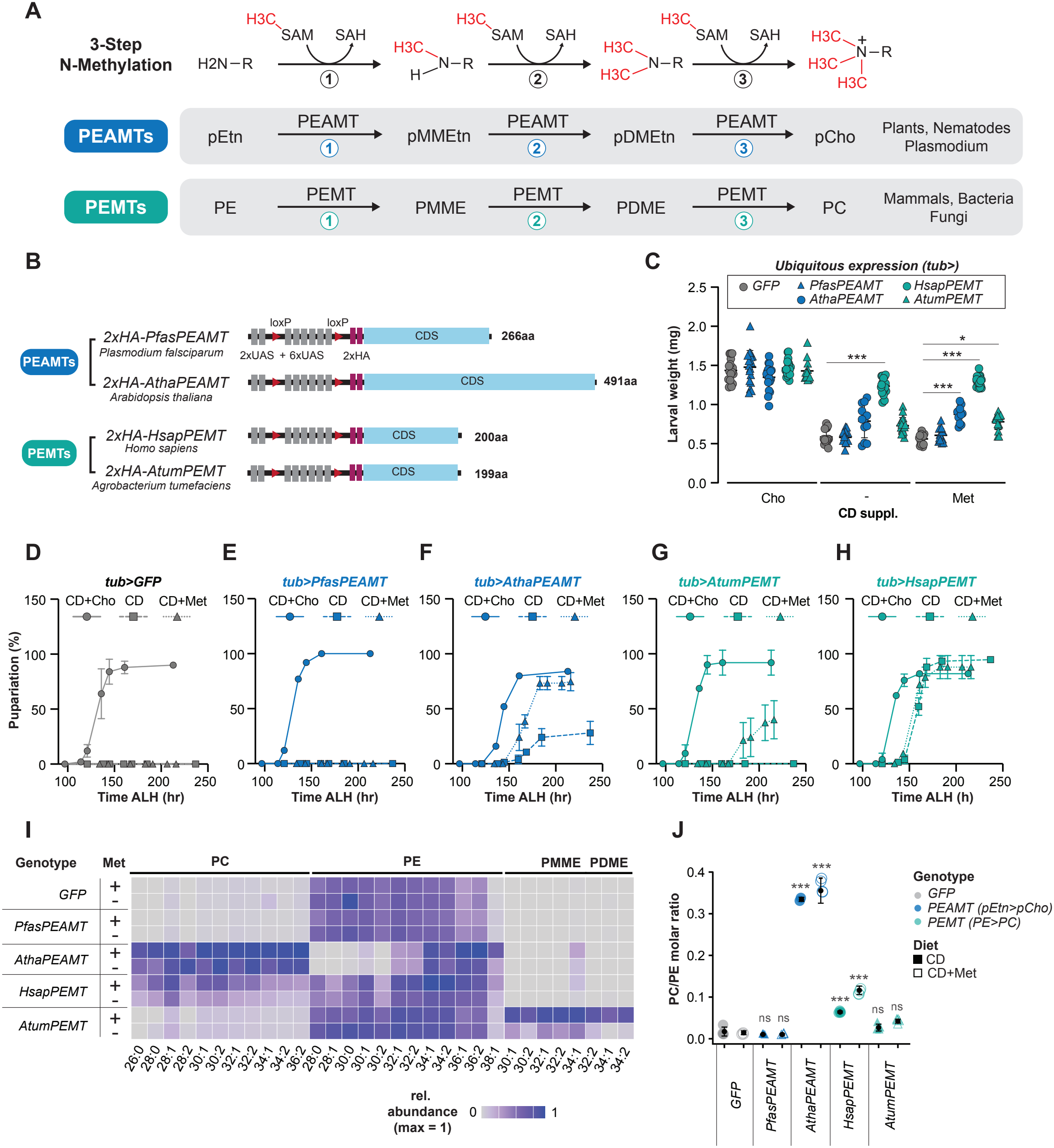
Heterologous expression of PEMT or PEAMT promotes growth without dietary choline. **A.** Schematic representation of the two choline-producing methylation pathways present in plants and animals. In plants, PEAMT methylates phosphoethanolamine (pEtn) to generate phosphocholine (pCho), whereas in mammals, PEMT catalyzes the methylation of phosphatidylethanolamine (PE) to phosphatidylcholine (PC). **B.** Schematic overview of constructs generated for heterologous expression of PE(A)MTs in *Drosophila* tissues. **C.** Body weight of third-instar larvae expressing GFP (gray) or the indicated PEAMT (green) or PEMT (blue) methyltransferases, reared on choline-deficient diet alone (CD) or supplemented choline (CD + Cho) or L-methionine (CD + Met). Bars represent mean ± SD and each data point represents the mean of a group of 3 larvae. Statistics were performed on the mean of three independent experiments. *** p < 0.001, * p < 0.1 by two-way ANOVA, followed by post-hoc comparisons (PE(A)MTs vs. GFP within each diet) by emmeans with Dunnett-style adjustment. **D-H**. Pupariation rate of larvae ubiquitously expressing GFP or the indicated PE(A)MTs methyltransferase and reared on choline-deficient diet alone (CD, dashed line) or supplemented with choline (CD + Cho, solid line) or L-methionine (CD + Met, dotted line). **I.** Heatmap of the relative abundance of phosphatidylcholine (PC), phosphatidylethanolamine (PE), and the intermediate methylated phospholipids phosphatidyl-N-methylethanolamine (PMME) and phosphatidyl-N,N-dimethylethanolamine (PDME) in larvae reared on a choline-deficient diet alone (-) or supplemented L-methionine (+). For each lipid species, abundances were normalized to the maximum observed value for that species (scale: 0–1). Data represent the mean of four biological replicates. **J.** Molar PC-to-PE ratio in extracts from third-instar larvae reared on the indicated diets. Bars represent mean ± SD and each data point represents one biological replicate. *** corresponds to p < 0.001 by two-way ANOVA, followed by post-hoc comparisons (*PE(A)MTs* vs. *GFP* within each diet) by emmeans with Dunnett-style adjustment.

On CD, larvae expressing GFP, *Plasmodium PEAMT* (*PfasPEAMT*) or *Agrobacterium* PEMT (*AtumPEMT*) failed to grow or pupariate but a minority of those expressing *Arabidopsis PEAMT* (*AthaPEAMT*) did reach pupariation, albeit with a significant delay (**Figures 2C-2G**). More strikingly, nearly all larvae ubiquitously expressing human *PEMT* (*HsapPEMT*)) were able to grow and pupariate with only a minor delay (**Figures 2C** and **2H**). Given that PEAMT and PEMT both use S-adenosylmethionine (SAM) as a cofactor (**Figure 2A**), we reasoned that insufficient methyl donors in the diet could compromise their effectiveness. CD was therefore supplemented with an additional 1 mM of methionine, which improved larval survival for *AtumPEMT* as well as *AthaPEAMT*, although it had little if any effect on the already high performance of *HsapPEMT* (**Figures 2C-2H**). Lipidomic analysis showed that larvae expressing *AthaPEAMT* or *HsapPEMT*, reared on CD with or without additional methionine, contained abundant PCs (**Figure 2I**). Moreover, *AthaPEAMT* and to a lesser extent *HsapPEMT* reduced the relative overabundance of PE that is a characteristic of the CD lipidome (**Figures 2I** and **2J)**. Larvae expressing *AtumPEMT* barely synthesized any PCs but they did accumulate mono- and di-methylated PE intermediates (PMME and PDME), which increased with additional dietary methionine (**Figure 2I**). *AtumPEMT* may therefore be efficient at catalyzing the first and second but not the third methylation step of PC synthesis, likely explaining why it is poor at supporting growth and development on CD. Surprisingly, *AthaPEAMT* was more efficient than *HsapPEMT* in terms of PC synthesis yet much less able to support growth and development. The finding that additional dietary methionine greatly improved the survival of *AthaPEAMT* expressing larvae is consistent with the hypothesis that this essential amino acid is depleted by ubiquitous enzyme activity, thus compromising viability. In line with this, *AthaPEAMT* expression restricted to the fat body, the insect equivalent of liver and adipose tissue^30^, with *Lpp-GAL4*, or to midgut enterocytes with *mex1-GAL4* promoted faster development and greater survival than did ubiquitous (*tub-GAL4*) expression on CD (**Extended Figures 2A-2D**). Conversely, *HsapPEMT* ubiquitous expression was more efficient than either fat body or midgut restricted expression at stimulating development and survival on CD (**Extended Figures 2A-D**). Interestingly, fat body expression of *AthaPEAMT* supported fast larval growth and development better than *HsapPEMT* (**Extended Figures 2A-2F**). Together, these experiments demonstrate that a heterologous genetically-encoded source of phosphocholine in the fat body is sufficient to substitute for the essential role of dietary choline in organismal growth, development and survival.

### Dietary L-carnitine substitutes for choline in growth, development and phospholipid synthesis

Given that most insects lack recognizable PE(A)MT enzymes^26^, we reasoned that they may have evolved other ways to survive on diets deficient in choline. Interestingly, it was shown in the 1950s that *Drosophila* and several other insects can utilize an alternative QAC, L-carnitine, in place of dietary choline^25,31–34^. However, the identities of the enzymes and reaction pathways involved in insect L-carnitine metabolism have remained unclear for well over half a century.

In *Drosophila* and other animals, L-carnitine can be obtained from the diet and/or synthesized from trimethylysine (TML), a degradation product of methylated proteins, via a four-step pathway^35,36^ (**Figure 3A**). Regular HolFast contains choline but not TML or any other QACs except for very low levels of L-carnitine. We found that supplementation of CD with either L-carnitine or its precursor TML rescued larval growth and pupariation albeit somewhat less well than with choline but trimethylamine (TMA), a bacterial degradation product of L-carnitine, did not (**Figures 3B-3D**). This suggests that *Drosophila* is not only able to utilize L-carnitine in place of choline, but it also has the complete four-step enzymatic pathway to synthesize it from TML.

**Figure 3:**
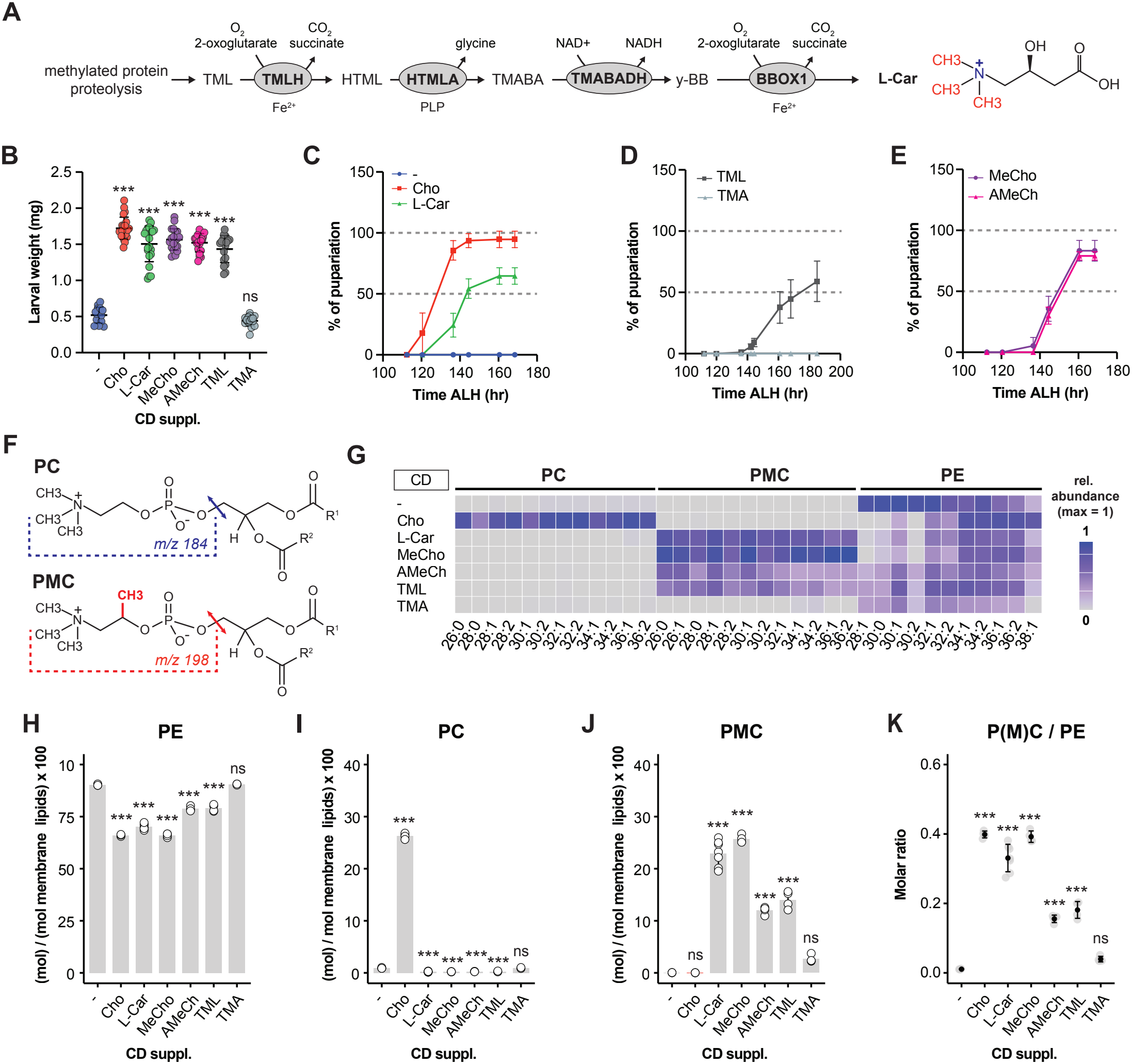
L-carnitine promotes larval growth and phospholipid synthesis without dietary choline. **A.** Schematic overview of the L-carnitine synthesis pathway. **B.** Body weight of third-instar larvae reared on a choline-deficient diet alone (blue) or supplemented with the indicated metabolites: choline (Cho, red), L-carnitine (L-Car, green), 2-methylcholine (MeCho, purple), acetyl-2-methylcholine (AMeCh, pink), trimethyllysine (TML, dark grey) or trimethylamine (TMA, light grey). Bars represent mean ± SD and each data point represents the mean of a group of 3 larvae. Statistics were performed on the mean of three independent experiments. *** corresponds to p < 0.001 by one-way ANOVA, followed by Dunnett’s test vs. CD. **C.** Pupariation rate of larvae reared on a choline-deficient diet alone (blue) or supplemented with choline (red) or L-carnitine (green). Number of replicate vials for each curve: n = 3. **D.** Pupariation rate of larvae reared on choline deficient diet supplemented with L-carnitine precursor trimethyl-lysine (TML, dark grey) or trimethylamine (TMA, light grey). Number of replicate vials for each curve: n = 3. **E.** Pupariation rate of larvae reared on a choline-deficient diet supplemented with 2-methylcholine (MeCho, purple) or acetyl-2-methylcholine (AMeCh, pink). Number of replicate vials for each curve: n = 3. **F.** Schematic representation of the diagnostic headgroup fragments of phosphatidylcholine (PC; *m/z 184*) and the expected diagnostic headgroup fragment of phosphatidyl-2-methylcholine (PMC; *m/z 198*) in positive-ion polarity. **G.** Heatmap of the relative abundance of phosphatidyl-2-methylcholine (PMC), phosphatidylcholine (PC) and phosphatidylethanolamine (PE) species in larvae reared on a choline-deficient diet supplemented with the indicated metabolites (mean of four biological replicates). For each lipid species, abundances were normalized to the maximum observed value for that species (scale: 0–1). **H-J.** Quantification of relative PE (H), PC (I) and PMC (J) amounts in whole larvae lipid extract. Bars represent mean ± SD and each data point represents one biological replicate (n = 4).*** corresponds to p < 0.001 by one-way ANOVA, followed by Dunnett’s test vs. CD. **K.** Molar P(M)C-to-PE ratio in extracts from third-instar larvae reared on the indicated diets. Bars represent mean ± SD and each data point represents one biological replicate (n = 4). *** corresponds to p < 0.001 by one-way ANOVA, followed by Dunnett’s test vs. CD.

We next investigated the mechanism by which dietary L-carnitine substitutes for choline in *Drosophila* development and survival. Thin-layer chromatography studies the 1960s suggested that some insects can catabolize L-carnitine via an unidentified enzyme to produce a methyl-branched choline analog, 2-methycholine (MeCho, also called β-methyl-choline), which can then be incorporated into phospholipids^33,37–39^. A recent study used modern lipidomics methods to validate these findings and also to show that commensal bacteria can provide PC to *Drosophila* adults fed a choline-deficient diet^40^. Consistent with the early and more recent studies, we observed that chemically pure 2-methylcholine or its ester, acetyl-2-methylcholine (AMeCh also called methacholine) could rescue larval growth and development on CD (**Figures 3B**, **3E** and **Extended Figure S8**). Importantly, lipidomics also revealed that swapping dietary choline with L-carnitine, its precursor (TML) or its putative downstream metabolite (2-methylcholine) eliminated almost all PCs from larvae, indicating that any contribution from commensal bacterial is minimal on CD, which contains antibiotics^27^ (**Figures 3F** and **3G**). Concomitant with the loss of PCs was the appearance of an unusual and abundant class of larval phospholipids that differ from PCs in two important ways. They have longer liquid chromatography (LC) retention times and they fragment in MS/MS to give an *m/*z 198 head group ion, diagnostic for 2-methylcholine, rather than the characteristic *m/z* 184 of choline (**Figures 3F** and **Extended Figures 3A-3C**). These PC analogs, hereafter called phosphatidyl-2-methylcholines (PMCs), share remarkably similar fatty-acyl chain compositions with PCs (**Figure 3G**). PMCs do not appear to interfere with the whole body levels of larval PEs and, for CD supplemented with L-carnitine or 2-methylcholine, the PMC:PE molar ratios are similar to the PC/PE ratios obtained with CD supplemented with choline (**Figures 3H-K**). Likewise, tissue-specific lipidomics indicates that PE levels and P(M)C: PE ratios in the brain, fat body, gut and carcass are comparable between larvae raised on CD supplemented with choline or L-carnitine **(Extended Figures 4A-4D**). We also found that BA, an intermediate of choline oxidation (**Figure 1A**), supports larval development on CD but it drives PC not PMC synthesis, suggesting it is not converted into 2-methylcholine (**Figures 3H-K**). Together, these findings demonstrate that L-carnitine or its putative downstream metabolite 2-methylcholine can efficiently substitute for choline in larval growth and development, replacing PCs with similar molar amounts of PMCs.

**Figure 4:**
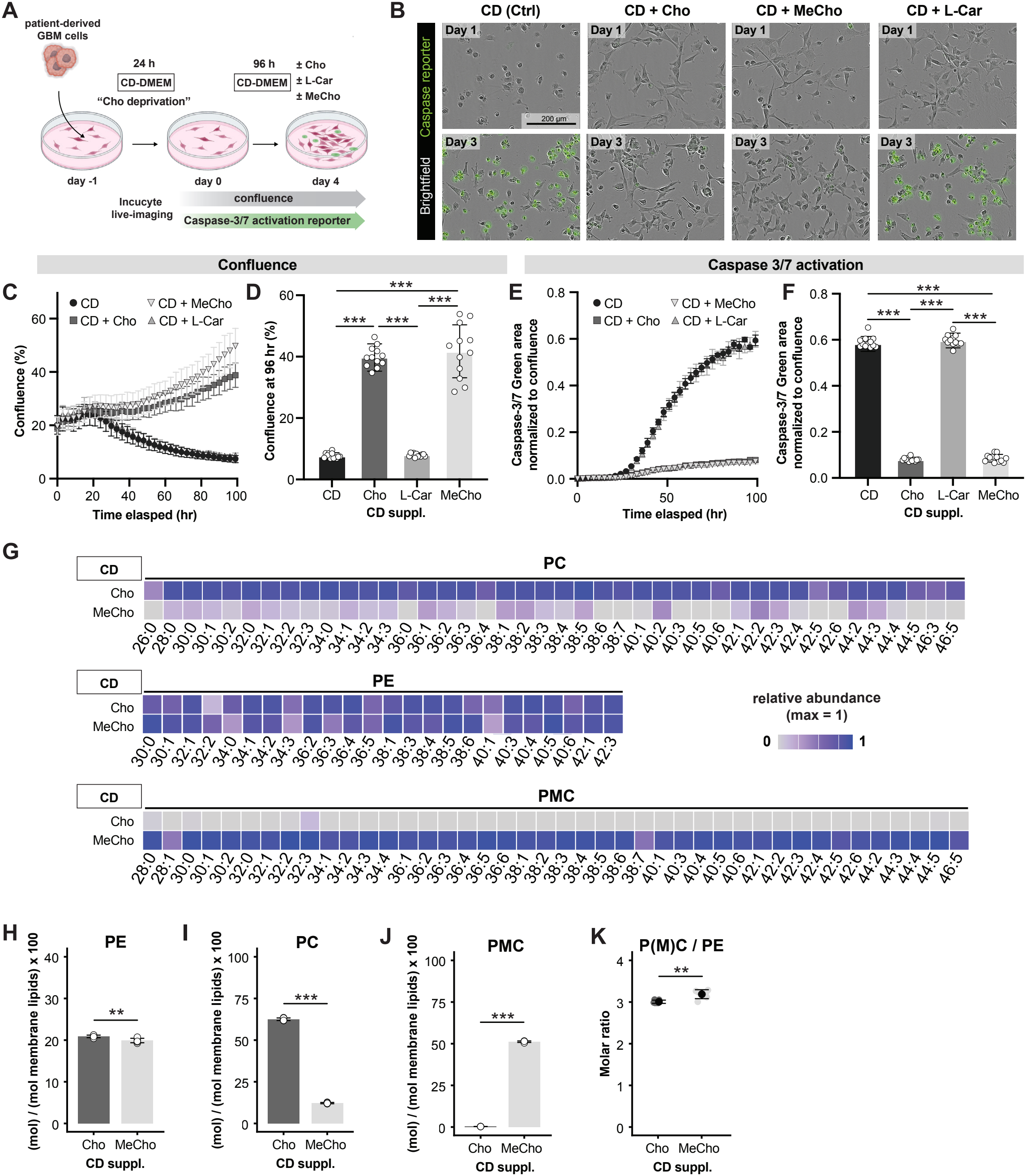
2-methylcholine promotes proliferation and phospholipid synthesis in a choline-deficient human cancer cell line. **A.** Schematic depiction of the assay. Patient-derived glioblastoma (GBM) cells (GCGR-E27) were pre-incubated for one day in choline-deficient medium alone (CD) (day-1) and subsequently switch to a choline-deficient medium alone (CD) or supplemented with choline (Cho), 2-methylcholine (MeCho) or L-carnitine (L-Car) and grown over three days. **B.** Micrograph of GCGR-E27 cells grown for 1 or 3 days in a choline-deficient medium alone or supplemented with choline (Cho), 2-methylcholine (MeCho) or L-carnitine (L-Car). Cell shape and confluence is visible as brightfield, and cell death is revealed with caspase activity reporter (green). **C.** % of confluence of GCGR-E27 cells grown in a choline-deficient medium alone or supplemented with of choline (Cho), 2-methylcholine (MeCho), or L-carnitine (L-Car). Graphs represent mean ± SD (n=4). **D.** % of confluence after 3 days of culture of GCGR-E27 cells in choline-deficient medium alone or supplemented with choline (Cho) or 2-methylcholine (MeCho). Bars represent mean ± SD and each data point represents one biological replicate (n = 12). *** indicate p-value < 0.001, determined by one-way ANOVA with Tukey’s HSD post hoc test. **E.** Caspase-activity reporter fluorescence over time in GCGR-E27 glioblastoma cells cultured in choline-deficient medium alone or supplemented with choline (Cho), 2-methylcholine (MeCho) or L-carnitine (L-Car). Graphs represent mean ± SD (n=4). **F.** Barplot depicting caspase-activity reporter fluorescence after 3 days of culture of GCGR-E27 glioblastoma cells in choline-deficient medium alone or supplemented with choline (Cho), 2-methylcholine (MeCho) or L-carnitine (L-Car). Bars represent mean ± SD and each data point represents one biological replicate (n = 12). *** indicate p-value < 0.001, determined by one-way ANOVA with Tukey’s HSD post hoc test. **G.** Heatmap of the relative abundance of phosphatidylcholine (PC), phosphatidylethanolamine (PE) and phosphatidyl-2-methylcholine (PMC) in GCGR-E27 cells cultured in choline-deficient medium supplemented with choline (Cho) or 2-methylcholine (MeCho). For each lipid species, abundances were normalized to the maximum observed value for that species (scale: 0–1). Data represent the mean of six biological replicates. **H-J.** Quantification of relative PE (**H**), PC (**I**) and PMC (**J**) amounts in GCGR-E27 cells cultured in choline-deficient medium supplemented with choline (Cho) or 2-methylcholine (MeCho). Bars represent mean ± SD and each data point represents one biological replicate (n = 6). ** p < 0.01, *** p < 0.001 by Welch’s *t*-test. **K.** Molar P(M)C-to-PE ratio in GCGR-E27 cells grown in a choline-deficient medium supplemented with choline (Cho) or 2-methylcholine (MeCho). Bars represent mean ± SD and each data point represents one biological replicate (n = 6 per group). ** p < 0.01 by Welch’s *t*-test.

### 2-methylcholine rescues the phospholipid synthesis and growth of choline-deficient human cells

In humans and other mammals, choline is an essential dietary nutrient^2,3^. It is also considered a necessary component of the culture medium for many human cell lines including those derived from glioblastomas^41,42^. Our *Drosophila* findings now raise the question as to whether human cells can utilize L-carnitine or 2-methylcholine in place of choline. To address this, we cultured GCGR-E27 patient-derived glioblastoma cells^43^ and live-imaged cell confluence and caspase activation, a marker of apoptosis, over a 4-day time window (**Figure 4A**). In the absence of choline, GCGR-E27 cells failed to proliferate and underwent substantial apoptosis (**Figures 4B-4F**). In contrast, supplementation of the medium with either choline or 2-methylcholine, although not L-carnitine, efficiently rescued confluency and strongly suppressed apoptosis (**Figures 4B-4F**). Lipidomics demonstrated that, like *Drosophila* larvae, human glioblastoma cells grown on 2-methylcholine medium have a similar repertoire of PEs as those grown on choline medium but they accumulate PMCs in place of PCs (**Figures 4G-4J**). Furthermore, the P(M)C:PE ratios of GCGR-E27 cells were remarkably similar on choline and 2-methylcholine medium, indicating that PMCs are as tightly regulated as PCs in human cells, as they are in *Drosophila* (**Figure 4H**). These striking results together demonstrate that human cells in culture can utilize 2-methylcholine in place of choline to replace PCs with PMCs and to support growth.

### Fat body *Iflex* expression is required for growth and PMC synthesis on an L-carnitine diet

We set out to identity the as-yet-unknown enzyme(s) in *Drosophila* that catalyze the synthesis of 2-methylcholine from L-carnitine. We reasoned that the expression of such an enzyme could be demand led — high on dietary L-carnitine but low on choline. Bulk RNA sequencing was therefore used to compare the transcriptomes of the fat body, gut, carcass and CNS dissected from larvae reared on CD supplemented with either L-carnitine or choline. For the fat body, an MA plot revealed that one gene (*CG10814*) stands out as being more highly upregulated than any other on an L-carnitine relative to a choline diet (**Figure 5A**). *CG10814* is a gene of unknown function that is induced by the absence of dietary choline without (∼ 30 fold) or with (∼15 fold) L-carnitine supplementation (**Figures 5A** and **5B**). It is one of three *Drosophila* homologs (CG10814, CG5321 and CG14630) of human γ-butyrobetaine hydroxylase 1 (BBOX1), the enzyme catalyzing the final step of L-carnitine biosynthesis (**Figure 3A**). Molecular phylogeny suggests that these three *Drosophila* homologs arose by duplications of a BBOX1 ancestral gene early in the evolution of Cyclorrhapha (∼65 Mya) and that they are broadly conserved within this major Dipteran infraorder, although the loss of one or two copies in a few of the species examined may indicate dispensability in some cases (**Extended Figure 6**).

**Figure 5.**
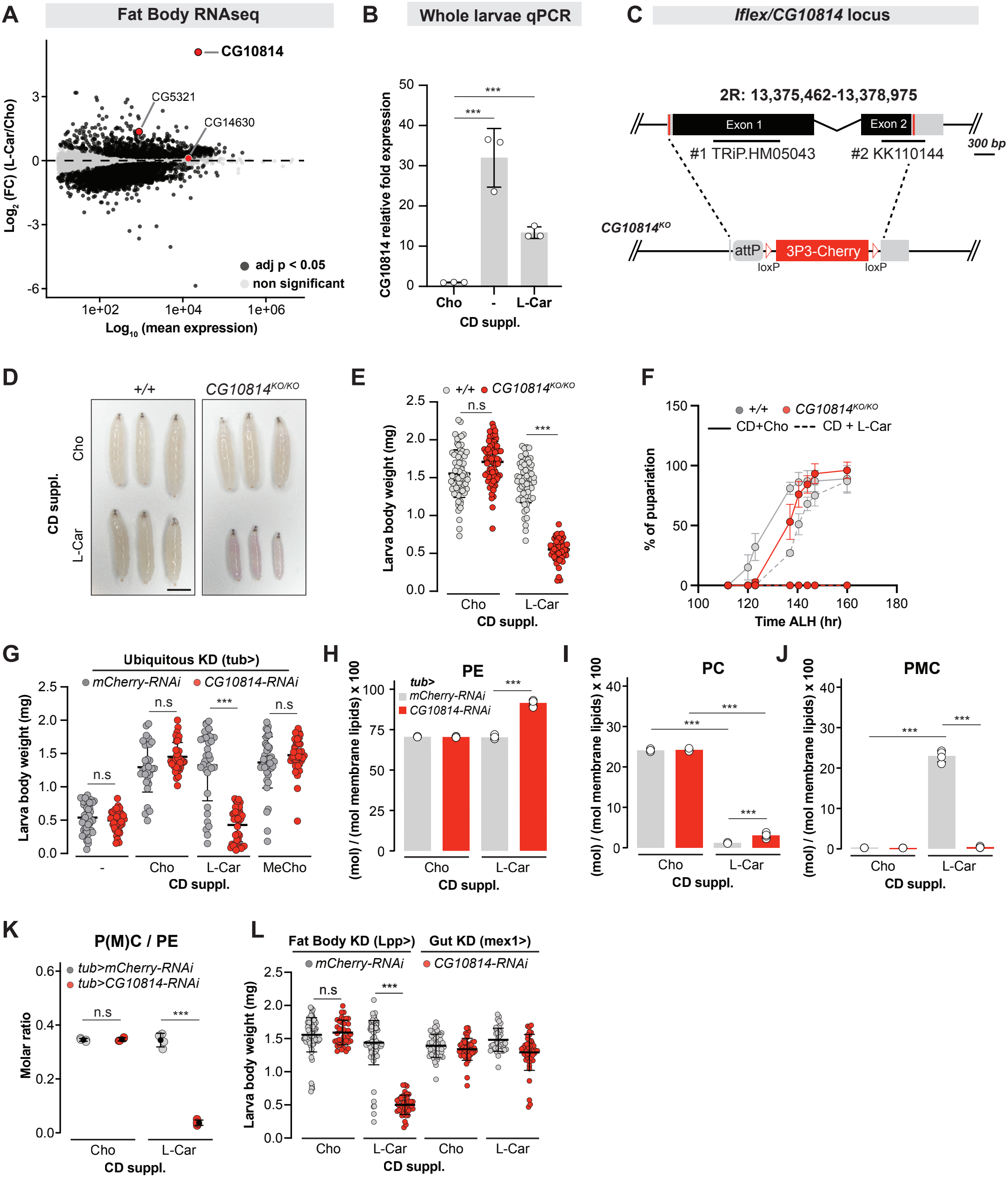
Iflex/CG10814 is required for L-carnitine-dependent larval growth and PMC synthesis. **A.** MA plot of gene expression changes in the fat body of larvae reared on choline-deficient diet (CD) supplemented with choline (Cho) or L-carnitine (L-Car). Each data point represents one gene; x axis indicates the mean gene expression and y-axis the shrunk log_2_ fold change between CD + Cho and CD + L-Car. Genes that are significantly differentially expressed are indicated in black, genes that are not significantly changed in grey. The three homologs of human *BBOX1* including *CG10814* the highest fold change on L-carnitine diet, *CG5321* and *CG14630* are indicated with red dots. **B.** Relative *CG10814* mRNA levels in third-instar larvae reared on choline-deficient diet alone or supplemented with choline (Cho) or L-carnitine (L-Car). Expression levels were normalized to Rp49 and expressed relative to CD + choline diet. Bars represent mean ± SD and each data point represents one biological replicate (n = 3). *** indicate p-value < 0.001, determined by one-way ANOVA with Tukey’s HSD post hoc test. **C.** Schematic representation of the *Iflex/CG10814* locus on the second chromosome and the sequences targeted by two non-overlapping RNAi constructs (top). Red lines indicate CRISPR target sites used to replace the coding region of *CG10814* by an attP landing site and a *3P3-Cherry* selection cassette to generate a knockout allele (*CG10814^KO^*, bottom). **D.** Representative brightfield images of third-instar male larvae *w^1118^ iso31* (*+/+*) or *CG10814* null mutant (*CG10814^-/-^*) and reared on choline-deficient diet (CD) supplemented with choline (Cho) or L-carnitine (L-Car). *CG10814^KO^* larvae appear pale pink due to expression of the *3P3-Cherry* cassette induced by *CG10814* regulatory regions. Scale bar: 1 mm. **E.** Body weights of *w^1118^ iso31* (*+/+,* grey) or *CG10814* null mutant (*CG10814^KO/KO^*, red) larvae reared on a choline-deficient diet alone (CD) or supplemented with choline (Cho) or L-carnitine (L-Car). Bars represent mean ± SD and each data point represents a single individual. Statistics were performed on the mean of three independent experiments. *** corresponds to p < 0.001 by two-way ANOVA, followed by post-hoc comparisons (*CG10814^KO^* vs. *+/+* within each diet) by emmeans with Dunnett-style adjustment. **F.** Pupariation rates of *w^1118^ iso31* (*+/+*, grey) or *CG10814* null mutant (*CG10814^KO/KO^*, red) larvae reared on choline-deficient diet supplemented with choline (Cho, solid line) or L-carnitine (L-Car, dashed line). Number of replicate vials for each curve: n = 3. **G.** Body weights of third-instar larvae ubiquitously expressing RNAi against *mCherry* (control, grey) or *CG10814* (TRiP.HM05043, red) and reared on a choline-deficient diet alone (CD) or supplemented with choline (Cho), L-carnitine (L-Car), or 2-methylcholine (MeCho). Bars represent mean ± SD and each data point represents a single individual. Statistics were performed on the mean of three independent experiments. *** corresponds to p < 0.001 by two-way ANOVA, followed by post-hoc comparisons (*CG10814-RNAi* vs. *mCherry-RNAi* within each diet) by emmeans with Dunnett-style adjustment. **H-J.** Quantification of relative PE (**H**), PC (**I**) and PMC (**J**) abundance in larvae ubiquitous expressing RNAi against mCherry (control) or CG10814 and reared on a choline-deficient diet supplemented with choline (Cho) or L-carnitine (L-Car). *** corresponds to p < 0.001 by two-way ANOVA, followed by Tukey’s HSD post hoc test. **K.** Molar P(M)C-to-PE ratios in extracts from third-instar larvae reared on the indicated diets. *** corresponds to p < 0.001 by two-way ANOVA, followed by post-hoc comparisons (*CG10814-RNAi* vs. *mCherry-RNAi* within each diet) by emmeans with Dunnett-style adjustment. **L.** Body weights of larvae with fat body- (*Lpp-GAL4*) and gut-specific (*mex1-GAL4*) knockdown of *mCherry* (control, grey) or *CG10814* (red) and reared on a choline-deficient diet (CD) supplemented with choline (Cho) or L-carnitine (L-Car). Bars represent mean ± SD and each data point represents a single individual. Statistics were performed on the mean of two independent experiments for each driver separately. *** corresponds to p < 0.001 by two-way ANOVA, followed by post-hoc comparisons (*CG10814-RNAi* vs. *mCherry-RNAi* within each diet) by emmeans with Dunnett-style adjustment.

In contrast to the strikingly high upregulation in the fat body of *CG10814* on an L-carnitine relative to a choline diet, *CG5321* is less strongly induced and *CG14630* expression remains largely unchanged in this tissue (**Figure 5A** and **Extended Figure 5A**). *CG10814* is also modestly induced in the gut but none of the three BBOX1 homologs are consistently upregulated in the carcass or brain (**Extended Figure 5A**). To define the functions of each of the three BBOX1 orthologs, they were knocked down using RNAi expressed via the GAL4/UAS system^29^. Ubiquitous (*tub-GAL4*) knockdown of an enzyme dedicated to 2-methylcholine synthesis from L-carnitine is predicted to be lethal on CD supplemented with L-carnitine but not choline. Ubiquitous *CG5321* knockdown, however, compromised larval growth on both choline and L-carnitine diets and *CG14630* knockdown had little or no effect on either diet. In contrast, ubiquitous knockdown of the gene most strongly induced by dietary L-carnitine, *CG10814,* strongly decreased larval growth specifically on an L-carnitine but not a choline diet (**Extended Figures 5B-C)**. This was the case for two non-overlapping hairpin *UAS-RNAi* constructs as well as a null allele we generated using a CRISPR-Cas9 approach (**Figures 5C-G** and **Extended Figures 5D-5H**). Together, these genetic manipulations indicate that *CG10814* is specifically required for growth and development on an L-carnitine but not a choline diet. Given that wildtype larvae are flexitarian with respect to these two diets but *CG10814* mutants are not, we hereafter call this gene *inflexitarian* (*iflex*). Importantly, dietary supplementation with 2-methylcholine fully rescued the *iflex* growth phenotype on CD (**Figure 5G**). Together with the previous finding, this strongly suggests that the Iflex enzyme functions downstream of L-carnitine but upstream of 2-methylcholine. Consistent with this, ubiquitous knockdown of *iflex*, but not either of its two paralogs, blocked the incorporation of 2-methylcholine into phospholipids (PMCs) on an L-carnitine diet (**Figure 5H-K** and **Extended Figure 5I**). We then knocked-down *iflex* in each of its two main larval sites of expression using specific GAL4 drivers. This revealed that loss of *iflex* activity in the fat body (*Lpp-GAL4*) but not the gut (*mex1-GAL4*) is sufficient to recapitulate the growth phenotype of the whole-body knockdown (**Figure 5L**). In summary, dietary choline deficiency induces *iflex* expression in the fat body, which is the only *Drosophila BBOX1* homolog essential for survival and L-carnitine dependent synthesis of PMCs, likely via a 2-methylcholine precursor.

### L-carnitine is a predicted Iflex substrate

Given that Iflex/CG10814 functions downstream of L-carnitine, probably in its catabolism, it is surprising that it is homologous to BBOX1, a human 2-oxoglutarate (α-ketoglutarate) dependent dioxygenase (2OGDD) required for L-carnitine synthesis^44,45^. To explore whether L-carnitine could be a substrate rather than a product of Iflex, we used AlphaFold3 to generate structural models of this enzyme in complex with Fe²⁺, 2-oxoglutarate and L-carnitine, performing 100 independent runs (500 models total) to assess prediction robustness. Confidence metrics were highly consistent across all 500 models (mean pTM = 0.88, mean ipTM = 0.95) with the top-ranked model showing high confidence (pTM = 0.89, ipTM = 0.96, ranking score = 0.97) (**Extended Figures 7A-7C**). Superimposition of the Iflex model onto the crystal structure of human BBOX1 (PDB 3MS5) revealed a highly conserved fold (backbone RMSD = 1.07 Å; **Figure 6A**).

**Figure 6.**
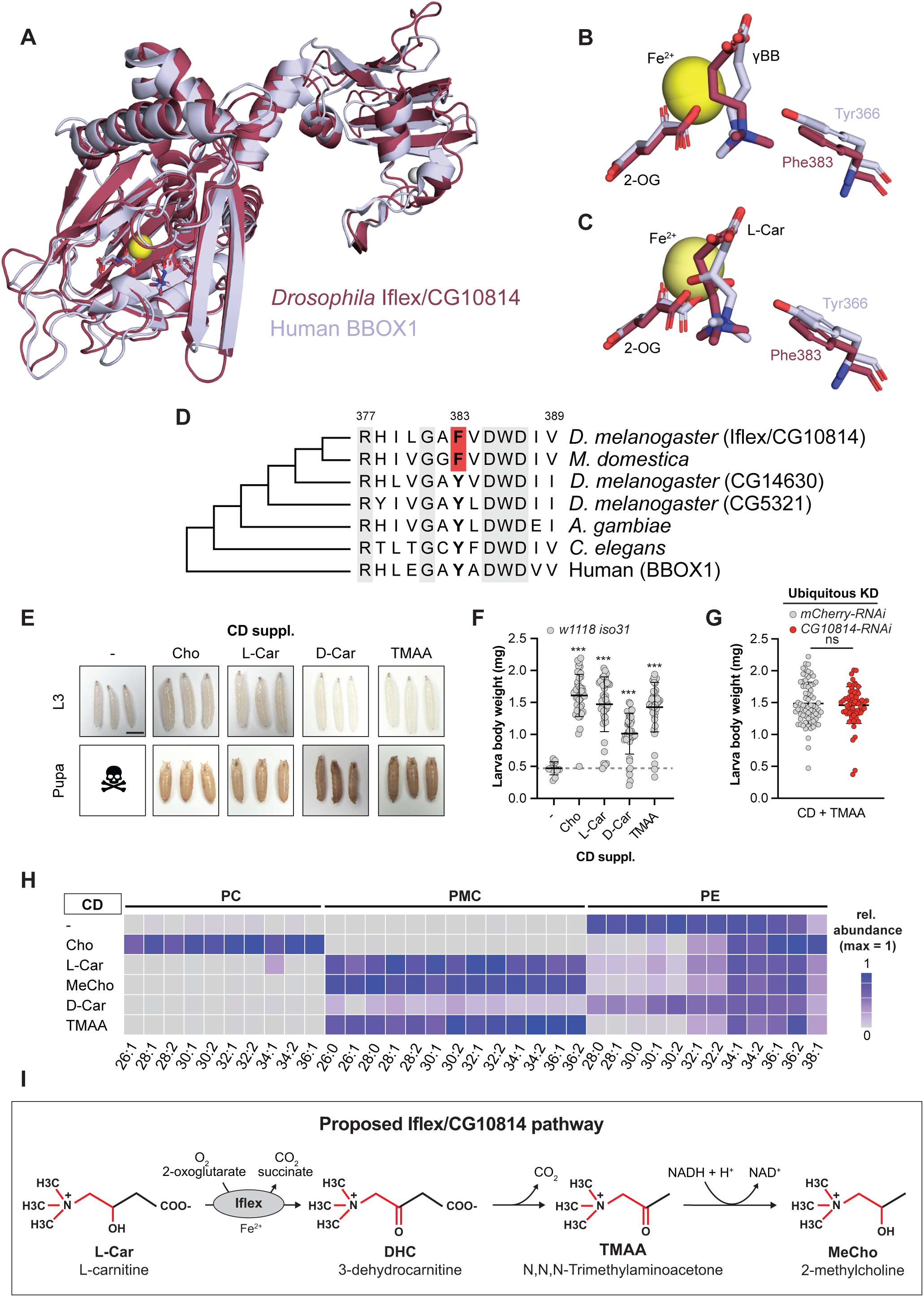
*Iflex/CG10814* encodes a predicted carnitine dioxygenase. A. Structural alignment of the AlphaFold3 model of Drosophila melanogaster Iflex/CG10814 (raspberry) with the human BBOX1 crystal structure (PDB: 3MS5, pale blue), yielding an RMSD of 1.068 Å. B. Superposition of the active sites of Iflex/CG10814 and human BBOX1 modelled with γ-butyrobetaine (γ-BB), Fe²⁺ and 2-oxoglutarate (2-OG) (see **Supplementary Movie 1**). C. Superposition of the active sites of Iflex/CG10814 and human BBOX1 modelled with L-carnitine, Fe²⁺ and 2-oxoglutarate (2-OG) (see **Supplementary Movie 2**). D. Multiple sequence alignment of representative BBOX-like proteins encompassing the active-site residue corresponding to Iflex/CG10814 Phe383. Conserved residues are shaded in grey and the Tyr-to-Phe substitution is highlighted in red. The cladogram was inferred from the complete protein alignment. **E.** Representative brightfield images of male third-instar larvae and pupae reared on a choline-deficient diet alone (-) or supplemented with choline (Cho), L-carnitine (L-Car), D-carnitine (D-Car) or the putative 2-methylcholine metabolic intermediate N,N,N-trimethylaminoacetone (TMAA). Scale bar: 1 mm. **F.** Body weight of *w^1118^ iso 31* third-instar larvae reared on CD alone (-) or supplemented with choline (Cho), L-carnitine (L-Car), D-carnitine (D-Car) or N,N,N-trimethylaminoacetone (TMAA). Bars represent mean ± SD and each data point represents a single individual. Statistics were performed on the mean of three independent experiments. *** corresponds to p < 0.001 by one-way ANOVA, followed by Dunnett’s test vs. CD. **G.** Body weight of third-instar larvae expressing ubiquitously RNAi targeting mCherry (control, gray), or Iflex/CG10814 (red, TRiP.HM05043) and reared on CD supplemented with N,N,N-trimethylaminoacetone (TMAA). Bars represent mean ± SD and each data point represents a single individual; ns, not significant by Welch’s *t*-test. **H.** Heatmap of the relative abundances of phosphatidyl-2-methylcholine (PMC), phosphatidylcholine (PC) and phosphatidylethanolamine (PE) molecules in larvae reared on a choline-deficient diet (-) alone or supplemented with the indicated metabolites (mean of four biological replicates). For each lipid species, abundances were normalized to the maximum observed value for that species (scale: 0–1). **I.** Proposed Iflex/CG10814-dependent metabolic pathway for converting L-carnitine to 2-methylcholine (MeCho). L-carnitine is first hydroxylated by Iflex to generate 3-dehydrocarnitine (DHC), which is subsequently decarboxylated to produce N,N,N-trimethylaminoacetone (TMAA). N,N,N-trimethylaminoacetone is then reduced to 2-methylcholine.

To enable direct structural comparisons, we generated equivalent AlphaFold3 models of BBOX1 and Iflex bound to γ-butyrobetaine or to L-carnitine, together with Fe²⁺ and 2-oxoglutarate. All such models were predicted with high confidence (pTM 0.88–0.94, ipTM 0.95–0.96) and structural superposition revealed similar ligand positioning in the γ-butyrobetaine-bound (RMSD = 1.04 Å) and L-carnitine-bound (RMSD = 1.05 Å) states, with most active-site residues conserved between the two proteins (**Figures 6B, 6C** and **Extended Figures 7D-7F**). One notable exception is in the substrate-binding pocket of BBOX1, where tyrosine (Y366) is replaced by phenylalanine in the equivalent position (F383) of Iflex (**Figures 6B-D**). The presence of phenylalanine (the F-type) is shared between Iflex and its Cyclorrhaphan homologs but is otherwise uncommon among BBOX1-like proteins, which mostly have a tyrosine at the corresponding position (the Y-type), as seen in CG5321, CG14630 and human BBOX1 (**Figure 6D** and **Extended Figure 6**). In common with Cyclorrhapha, a subset of the Culicidae species analyzed possess a second BBOX1-like protein bearing an F-type substitution. In these cases, however, phylogenetic analysis indicates that the F-type copy arose via an independent duplication within the mosquito lineage as it does not cluster with any of the three Cyclorrhaphan paralogues (**Extended Figure 6**). More generally, BBOX1 duplication and F-type paralog acquisition appear to have happened multiple times during insect evolution (**Extended Figure 6**). In *Drosophila* Iflex, the absence of the tyrosine hydroxyl group at position 383 creates additional space adjacent to the reactive hydroxyl moiety of L-carnitine, whereas in BBOX1 the substrate hydroxyl is oriented away from Tyr366 (**Figures 6B** and **6C** and **Supplementary Movies 1 and 2**). This predicts that F383 in Iflex may favour productive L-carnitine binding while preserving overall catalytic architecture. Together, the molecular docking and phylogenetic analyses are consistent with the hypothesis that a lineage-specific adaptation in substrate recognition allowed Iflex to accept L-carnitine as a substrate.

### TMAA is a precursor for 2-methylcholine synthesis that rescues the *Iflex* growth phenotype

We next sought to identify the Iflex-dependent catabolic pathway producing 2-methylcholine from L-carnitine. An important clue came from *in vitro* enzyme assays with recombinant human BBOX1 showing that L-carnitine is a poor substrate but it can be converted into *N,N,N*-trimethylaminoacetone (TMAA) with extended incubation times^44^. TMAA is a very similar molecule to 2-methylcholine, differing only by the substitution of the hydroxyl with a ketone group. Strikingly, dietary supplementation of CD with chemically pure TMAA efficiently rescued larval growth on CD, indicating that it may be a biologically relevant precursor to 2-methylcholine in *Drosophila* (**Figures 6E, 6F** and **Extended Figure 8A**). Larval growth on CD could also be partially rescued by dietary supplementation with the D enantiomer of L-carnitine (D-carnitine), which like its stereoisomer is a poor substrate of human BBOX1 but can also be inefficiently catabolized into TMAA^44^ (**Figures 6E** and **6F**). Importantly, TMAA is also able to rescue the growth of ubiquitous *Iflex* knockdown larvae (**Figure 6G**). This strongly suggests that the reduction reaction converting TMAA into 2-methylcholine is separate from the Iflex enzyme reaction and lies downstream of it. ^1^H and ^31^P-^1^H NMR experiments provide *in vivo* evidence that larvae can convert TMAA into a 2-methylcholine compound. Thus, the addition of TMAA to CD leads to the appearance of a phosphorylated derivative of 2-methylcholine (O-phospho-2-methylcholine) in larval hemolymph (blood) at mM concentrations (**Extended Figure 8B-D**). Circulating O-phospho-2-methylcholine is also observed at high concentrations following the addition of 2-methylcholine to CD whereas O-phosphocholine appears in the hemolymph with choline supplementation (**Extended Figure 8B-D**). Addition of TMAA to CD not only leads to hemolymph O-phospho-2-methylcholine but also to the synthesis of PMCs at levels similar to those supplemented with L-carnitine or 2-methylcholine (**Figure 6H**). These experiments strongly suggest that TMAA is a reaction intermediate that is efficiently converted into 2-methylcholine, which is then phosphorylated and incorporated into the headgroup of PMCs. Taking these results together, we propose that L-carnitine is converted into 2-methylcholine via a three-step metabolic pathway (**Figure 6I**). The 2-oxoglutarate dependent carnitine dioxygenase activity of Iflex generates 3-dehydrocarnitine (DHC), which is subsequently decarboxylated to form TMAA via a kinetically favorable reaction^44,46^. In turn, TMAA is reduced to form 2-methylcholine which can then be efficiently phosphorylated and incorporated, in place of choline, into PMCs.

## Discussion

This study reveals in molecular detail how *Drosophila* and other insects are able to adapt to choline deficiency. Whereas mammals and some other animals compensate to varying degrees for the absence of dietary choline by synthesizing it from ethanolamine containing precursors, *Drosophila* and other insects lack the necessary PE(A)MT enzymes. Instead, they have evolved an alternative strategy, the synthesis of 2-methylcholine from dietary L-carnitine. Interestingly, we find that both *Drosophila* and human cells can efficiently incorporate 2-methylcholine into PC analogs that support growth and are homeostatically regulated in a similar way as PCs themselves. We show that a previously uncharacterized *Drosophila* 2-oxoglutarate dependent dioxygenase, Inflexitarian (Iflex), is the long sought after enzyme responsible for the first step of insect L-carnitine catabolism and we also identify the two downstream metabolic steps producing 2-methylcholine. Iflex is closely related to the human enzyme synthesizing L-carnitine from γ-butyrobetaine, BBOX, but has phenylalanine in place of a more bulky tyrosine residue in the substrate binding pocket. Molecular docking shows how this lineage-specific adaptation of Iflex may favour L-carnitine as a reactant, enabling the first step of its catabolism into 2-methylcholine. We now discuss how these new findings challenge long-standing assumptions about L-carnitine metabolism and highlight the wider physiological relevance of the carnitine-methylcholine metabolic axis in both insects and mammals.

### Iflex is a predicted carnitine dioxygenase catalyzing the first step of 2-methylcholine synthesis

We identified an Iflex-dependent pathway for L-carnitine catabolism in Cyclorrhaphan flies that is distinct from those identified in bacteria, including human microbiota^47–49^. Bacteria convert L-carnitine into trimethylamine (TMA) or glycine-betaine (GB), whereas insects can generate 2-methylcholine which, unlike the two bacterial metabolites, can function as a choline headgroup analogue in phospholipids and efficiently rescue larval growth on a diet lacking choline. With our holidic diet, there is minimal if any contribution from commensal bacteria that could potentially synthesize PCs in a choline-independent manner and provide them to the host^40^.

The enzymatic mechanism underlying the conversion of L-carnitine to 2-methylcholine in insects has long remained elusive. Our finding that the first step of this reaction is likely catalyzed by Iflex challenges the interpretations of earlier biochemical studies using partially purified enzyme activities. These studies proposed that L-carnitine is metabolized into 2-methylcholine via a single hypothetical enzyme, carnitine decarboxylase (EC 4.1.1.42), reportedly using ATP and magnesium or pyridoxal-5-phosphate as cofactors^50,51^. Our evidence from genetics, chemical supplementation and molecular docking supports an alternative mechanism, namely that a predicted carnitine dioxygenase (Iflex), with 2-oxoglutarate, molecular oxygen and iron (II) as cofactors, catalyzes the first of three sequential reactions converting L-carnitine into 2-methylcholine. The enzymes mediating the remaining reactions are not yet known but it has been suggested that the second step, decarboxylation of DHC into TMAA, could proceed via facile nonenzymatic decarboxylation^44^. This might be the case for DHC in physiological solution but, at least in phosphate buffered saline, it remains stable for over a week (**Extended Figure 8A**). *In vivo* evidence for the third step of the proposed metabolic pathway came from the finding that the addition of TMAA to CD resulted in the appearance of hemolymph O-phospho-2-methylcholine as well as abundant PMCs in tissues. Hence, athough *Iflex* expression is largely restricted to the fat body and gut, 2-methylcholine could be incorporated into PMCs throughout the body via the transport of its O-phosphorylated derivative in the circulation.

### The Iflex pathway confers dietary and metabolic flexibility

We found that BBOX1 duplication is an innovation specific to Cyclorrhapha, a large suborder of Diptera that occupies a wide variety of ecological niches and includes carrion-feeding Calliphoridae and Sarcophagidae. L-carnitine is abundant in animal muscles and the ability to utilize this nutrient for 2-methylcholine synthesis may have contributed to the ecological success and adaptive radiation of Cyclorrhaphan flies. *Drosophila melanogaster* is a dietary generalist and larvae are known to be opportunistic flexitarians, engaging in conspecific or heterospecific necrophagy as well as predatory cannibalism when vegetarian resources become scarce^52–54^. Iflex may therefore confer a selective advantage in *Drosophila* and other Cyclorrhapha by promoting fast development on a broad range of food sources, including those of animal origin. *Iflex* is not, however, expressed constitutively on all diets. Instead, it is induced specifically by dietary choline deficiency in the fat body, the major tissue in which it is required for viability in this context. Similar induction might also be the case in adult flies as *Iflex/CG10814* is one of many genes upregulated in the abdomen of females fed a choline-deficient diet^40^. These findings raise the key question of how levels of dietary choline are sensed. Possibilities include monitoring choline at the level of membrane composition or via a mechanism involving CDP-choline pathway enzyme(s). Either way, sustained high expression of *Iflex* on an L-carnitine diet lacking choline implies that the relevant sensor can distinguish between choline and 2-methylcholine, even though both metabolites are functionally interchangeable as phospholipid headgroups.

The L-carnitine catabolic pathway that we identified in insects is unlikely to be highly active in humans and other mammals. Instead, gut bacteria utilize alternative aerobic and anaerobic pathways to catabolize L-carnitine into trimethylamine (TMA), which is then converted in the mammalian liver into trimethylamine N-oxide (TMAO), a molecule with diverse physiological and pathological functions^49^. Intriguingly, however, one study from the 1960s reported that labelled dietary L-carnitine can be converted into 2-methylcholine in rats^55^. It was also shown more recently that 2-methylcholine is an endogenous metabolite in the mouse brain and that its levels are higher in microglia than in astrocytes^56^. Therefore, although is not yet clear whether 2-methylcholine reaches levels sufficient to influence mammalian physiology, our findings do demonstrate that it can be utilized very efficiently by human cells for *de novo* phospholipid synthesis.

## Material and Methods

### HolFast diet preparation and supplementation

For all experiments, HolFast was prepared according to a previous publication^27^ except that choline and D/L-carnitine were removed to create the choline-deficient Diet (CD). All compounds were diluted in water to create a 10-20 mg/mL stock solution. CD was melted in a 70°C water bath over 10 min, cooled to 40°C and supplemented with the indicated compounds at 1.4 mM, the molar equivalent of choline in regular HolFast. The sources of all compounds used in dietary supplementations are provided in **Supplementary Table 2**.

### *Drosophila* stocks and husbandry

*Drosophila* stocks were kept at 25°C in a humidity-controlled chamber and maintained on standard yeast diet (STD)^28^. In most experiments, a Wolbachia-free isogenic *white^1118^* i*so31* line was used as the control strain^28^. The majority of stocks used in this study were obtained from Bloomington *Drosophila* Stock Centre (BDSC) including: *UAS-GFP* (#35786), *UAS-mCherry-RNAi* (#35785), *UAS-CG10814 RNAi#1* (#28557), *mex1-GAL4* (#91368), *Mef2-GAL4* (#27390), Df(2R)BSC273 (#23169), *UAS-CG5321-RNAi* (#57482) *and UAS-CG14630-RNAi* (#57565). The following stocks were obtained from the Vienna Drosophila Resource Center (VDRC): *UAS-CG10814 RNAi#2* (#108425), KK control line (#60101). *Lpp-GAL4*^57^ and *tubP-GAL4* ^58^ were also used. A complete list of stocks used in the study is provided in **Table 1**.

**Table 1.** *Drosophila* stocks.

| **Genotype** | **Chromosome** | **Source** |
|---|---|---|
| *w<sup>1118</sup> iso31* | X | Ref. <sup>28</sup> |
| *tubP-GAL4* | II | Ref. <sup>58</sup> |
| *Mef2-GAL4* | III | BDSC, #27390 |
| *mex1-GAL4* | II | BDSC, #91368 |
| *Lpp-GAL4* | III | Ref. <sup>57</sup> |
| *UAS-2xHA-PfasPEAMT* | III | This study |
| *UAS-2xHA-AthaPEAMT* | III | This study |
| *UAS-2xHA-HsapPEMT* | III | This study |
| *UAS-2xHA-AtumPEMT* | III | This study |
| *UAS-CG10814-RNAi#1* | III | BDSC, #28557 |
| *UAS-CG10814-RNAi#2* | II | VDRC, #108425 |
| *CG10814[KO]* | II | This study |
| *Df(2R)BSC273* | II | BDSC, #23169 |
| *UAS-CG5321-RNAi* | II | BDSC, #57482 |
| *UAS-CG14630-RNAi* | II | BDSC, #57565 |
| *UAS-mCherry-RNAi* | III | BDSC, #35785 |
| *UAS-GFP* | III | BDSC, #35786 |
| *40D-UAS (KK control line)* | II | VDRC, #60101 |

### Drosophila UAS constructs

The coding sequences of PEAMT1 (NMT1) from *Arabidopsis thaliana* (NM_112681.3), PMT from *Plasmodium falciparum* (AY429590.1), PEMT from *Homo sapiens* (NM_148173.2) and PmtA from *Agrobacterium tumefaciens* (CP072745.1, complement 2749080–2749673)^59–63^ were retrieved from GenBank and optimized for insect cell expression using the Genewiz codon optimization algorithm (Azenta Life Sciences). Optimized coding sequences were then fused with a 2xHA epitope tag at their N-terminal ends. The constructs were then synthesized by Azenta Life Sciences and cloned into the *2xUAS-LoxP-6xUAS-LoxP* expression vector *pW100* created for this study, which was derived from *pWALIUM10-roe* (DGRC Stock #1471).

### *Drosophila* transgenesis

Transgenic flies were generated via φC31 mediated insertion into predefined *attP* landing sites^64^. Briefly, embryos of the background *w^1118^; nos-φC31; attP2* were microinjected with the *UAS* construct plasmid (∼300ng/µL) to obtain F0 animals that were subsequently crossed to a *TM3/TM6B* balancer stock. Candidate recombinant flies were selected in the following generation (F1) based on presence of the *mini-white*^+^ transgene (orange eyes) and balanced over *TM6B*.

To generate the *iflex/CG10814* knockout line, the complete coding sequence (1546bp) was deleted and replaced by an integrase site (*attP*) using a previously described CRISPR/Cas9 strategy (Poernbacher 2019). Briefly, CRISPR target sites in *CG10814* were selected within the 5’UTR (ACCACTATGTCTTCCGATTGCGG) and the 3’UTR (CCTGATGCTCCTTAGATAGCAGG). Plasmids carrying the gRNA (pCFD4), and the homology arms (pTV_ΔattP_-Pax-Cherry) were co-injected into Cas9-expressing embryos (*nos-Cas9-mSA attP2*). Single surviving adults were then crossed to *w^1118^ iso31* flies and candidates selected based on the presence of the *3P3-Cherry* cassette. Candidates were subsequently validated by crossing with a second-chromosome deficiency line encompassing *CG10814* (*Df(2R)BSC273*), rearing trans-heterozygous larvae on CD+L-Car, and measuring weight and loss of *CG10814* expression via RT-PCR.

### Analysis of larval growth and development

First instar larvae (L1) were collected from agar-grape juice 0-3 hr after larval hatching (ALH) and transferred to vials containing different diets using blunt forceps. Larvae were then allowed to develop until the third instar, at the beginning of the wandering stage. For larval body weight measurement, larvae of both sexes were floated in glycerol 30% at 110 hr ALH, rinsed with PBS, briefly dried on a paper towel and weighed one by one, or in groups of three, using an MPE6.3P ultra-microbalance (Sartorius). For time-to-pupariation graphs, numbers of puparia were counted 1-2 times daily. Percentage pupariation represents the number puparia divided by the number of L1 (20-25) added to each vial.

### Lipid extraction of *Drosophila* whole larvae and tissues

L3 larvae (∼110 hr ALH) were floated in 30% glycerol rinsed three times with PBS, weighed and dissected in insect Ringer^65^. Samples were then homogenized in Precellys metal tubes (Bertin Technologies, P002290-LYSK0-A.0) containing 1.4 mm ceramic beads (Bertin Technologies) and 500 µL of methanol/chloroform (2:1, v/v). For each biological replicate, we used respectively 4 whole-larvae, 5 fat bodies, 5 guts, 5 carcasses (for muscles and epidermis) or 20 brains. Samples were collected in autosampler glass vials and stored at −80°C until lipid extraction. Lipids were extracted using an adapted Folch extraction method^66^. For the two-phase extraction 166µL of chloroform and 300 µL ultrapure water were added to each sample for a final solvent ratio of 2:2:1.8 methanol/chloroform/water. Sample were then vortexed thoroughly, and centrifugated for 10 min at 3000 rpm, before collection of the apolar phase in a new Safe-lock tube (Eppendorf). The amount of the lipid extract used for analysis corresponded to half a larva, for smaller larvae a proportionally larger fraction of the total lipid extract was analyzed to reach equivalent weight. For quality control and normalization, 10 µL of EquiSPLASH (Avanti Polar Lipids, 330731) was added to each organic phase sample before drying under nitrogen stream.

### LC-MS/MS Mass Spectrometry

Dried total lipid extracts were re-suspended in 100 µL of butanol/methanol (1:1, v/v) containing 10 mM ammonium formate. Lipids were separated by injecting 5 μL into a 2.1 × 100 mm, 1.8 μm C18 Zorbax Elipse plus column (Agilent) equipped with Agilent Eclipse plus C18 2.1 x 5 mm, 1.8 μm a guard column using a Dionex UltiMate 3000 LC system (ThermoScientific). An isocratic 2 minute equilibration of 45% B, followed by a 20 min elution gradient of 45% to 100% Solvent B was used, followed by a 5 min wash of 100% Solvent B and 3 min re-equilibration, where Solvent A was 10 mM ammonium formate in water (Optima LC-MS grade, Fisher Chemical) and Solvent B was water/acetonitrile/isopropanol (5:20:75, v/v/v) with 10 mM ammonium formate (Optima LC-MS grade, Fisher Chemical). Other parameters were as follows: flow rate 600 μL/min; column temperature 60°C; autosampler temperature 10°C. MS was performed with positive/negative polarity switching using a Orbitrap Exploris 240 (Thermo Scientific) with a HESI II (Heated electrospray ionization) probe. MS parameters were as follows: spray voltage 3.5 kV and 2.5 kV for positive and negative modes, respectively; ion transfer tube was set at 350°C and vaporizer at 400°C; sheath and auxiliary gases were 60 and 15 arbitrary units, respectively. The MS1 scans were acquired at 120,000 resolution (Full Width Half Maximum; FWHM) over a range of m/z 150–2000. The RF lens was 70%, the AGC target was standard, the maximum injection time was auto, and microscan was 1. Advanced peak determination and internal mass calibration using EASY-IC(TM) were enabled. AcquireX Deep Scan was used to create a background ion exclusion list from the solvent blank and an ion inclusion list from a pooled quality control (PBQC) sample. Default Deep Scan settings were used except that [M+H]+1, [M+NH4]+1 and [M-H]-1 were preferred ions and isotopes of fragmented precursors were excluded. Then, three injections of the PBQC were performed by AcquireX to generate MS2 spectra in each polarity. Monoisotopic precursor selection was enabled, the minimum intensity was 5e4, and targeted mass and targeted mass exclusions had 5 ppm mass windows. Ten precursor ions per scan were selected within a 0.4 Da isolation window and were fragmented by high energy collision-induced dissociation (10%, 20%, 45% normalized stepped collision energy), and their MS2 fragment ions were resolved in the Orbitrap at 60,000 resolution (FWHM) with standard AGC target, maximum injection time of 100 ms, and 1 microscan. After each ID injection, the m/z for resolved ions were automatically appended to the exclusion list for the subsequent injection. This entire procedure was repeated using the same samples but in negative ion mode. MS2 spectra for selected experimental samples were also generated using the same procedure. Data was recorded using Xcalibur 4.6.67.17 software (Thermo Scientific). Qualitative analyses and data processing (alignment, peak picking and deconvolution) were performed using Free Style 1.8 (Thermo Scientific) and Progenesis (Nonlinear Dynamics), respectively. Lipids were annotated by MS/MS rule-based library match using the R package LipidMatch v.4.2^67^ with customized *in-silico* fragment libraries for PMME, PDME, PMC. PC, PMC, PMME, PDME, were analyzed in positive ion mode, while PE, PI, PS, were analyzed in negative ion mode. Each lipid class was normalized to its corresponding internal standard (EquiSplash). Since no internal standard was available for PMC, PMME and PDME, the PC standard was used as a proxy for normalization for these classes. Data are expressed as percentage of total membrane lipid (sum of PE, PC, PMC, PI, PS, PMME, PDME). Data visualization and statistical analysis was performed using R (v. 4.3.2).

### Bulk RNA Sequencing

To compare gene expression changes in single tissues across different diets, male larvae (96 h ALH) were dissected in PBS to isolate fat bodies (5 per replicate), guts (5 per replicate), CNSs (20 per replicate) and carcasses (5 per replicate). Three independent biological replicates (n=3) were collected for each condition. Tissues were collected in Precellys tubes (P000912-LYSKA0) containing cold 500µL of TRizol Reagent (Invitrogen, 15596026) and lysed using a Precellys Evolution homogenizer (Bertin Technologies). Samples were collected on ice, briefly centrifuged to remove any debris and stored at −80°C until RNA extraction. After all samples were collected, RNA was extracted from TRizol homogenate using Direct-zol RNA kit (Zymo Research, R2062) according to manufacturer instruction. The Genomics Science Technology Platform (STP) at the Francis Crick Institute prepared sequencing libraries from 15 ng of RNA using the Watchmaker mRNA Library Prep Kit (modules K0105 and K0078), following the manufacturer’s protocols. Paired-end sequencing (100 bp) was performed on an Illumina NovaSeq X platform, with a minimum depth of 25 million reads per sample.

### RNA Sequencing Analysis

Raw sequencing reads were processed using the publicly available nf-core RNAseq pipeline (revision 3.22.0, https://zenodo.org/records/17734861). STAR^68^, via the transcript quantification software RSEM^69^, was used to align reads against the *Drosophila melanogaster* genome version BDGP6.54 and Ensembl BDGP6.54 release 115 annotations. Other options were left as default. Normalization of raw count data and differential expression analysis were performed using Bioconductor’s package DESeq2 (v1.46.0)^70^ within R 4.4.1. Pairwise differential expression analysis between diets within each tissue was assessed using the DESeq2’s Wald test with the design formula ∼ tissue∗diet and FDR control based on an independent hypothesis weighting (IHW)^71^. Shrunken log2 fold changes were calculated using the “lfcShrink” function with the “ashr” method^72^. The significance threshold for the identification of differentially expressed genes was set as an adjusted P < 0.05. Genes with a coefficient of variation (CV) greater than 1 were filtered out to minimize the impact of high within-condition variability.

### RT-qPCR

RNA from 3 male whole larvae (96 h ALH) was isolated in 3 replicates in the same way as described for bulk RNA sequencing. cDNA were synthesized from 60-500 ng of RNA using SuperScript IV First-Strand Synthesis Kit and Oligo(dT) primers (Invitrogen, 18091050). qPCR was performed using SYBR Green Master Mix (Roche Life Science, 04887352001) on a LightCycler 480 Instrument (Roche Life Science). Primer pairs were selected for *Rp49* (*RpL32*) (PD41810) and *iflex/CG10814* (PP21774) using FlyPrimerBank^73^, with amplicons of 117 bp and 113 bp, respectively.

### ^1^H and ^1^H-^31^P NMR

Ten third instar-larvae were bled in a in a drop of 0.9% w/v saline solution containing 25 mM sodium ^13^C-formate. The hemolymph extracted was then filtered through a 0.22-μm filter unit (Millipore), containing 200 µL of deionized water with 50 μM sodium-4,4-dimethyl-4-silapentane-1-sulfonate (DSS; Sigma). 200 µL was transferred to glass vials containing 500 µL methanol and 250 µL chloroform. Phase separation was achieved by addition of 250 μL chloroform and 250 μL deionized water, further vortexing and brief microcentrifugation. The polar phase was collected, dried under vacuum, resuspended in 170 μl PBS in deuterium oxide (99.95% D) and 160 μL was loaded into Bruker Biospin 3 mm NMR tubes. Standards were prepared at a concentration of 1 mM in PBS prepared in deuterium oxide (99.95% D), containing 0.1 mM DSS. Standards were also prepared in PBS in H2O containing 0.1 mM DSS to control for potential H-D exchange of CH protons through keto-enol isomerization.

NMR spectra were acquired at 25 °C with a Bruker Avance III HD instrument with a nominal ^1^H frequency of 700 MHz using 3 mm tubes in a 5 mm CPTCI cryoprobe. The standard Bruker 1D ^1^H noesypr1d (D2O) or zgesgp (H2O) pulse sequences were employed with 20 ppm sweep width, 1 s relaxation delay and 4 s acquisition time. Four dummy scans and 128 transients were acquired. Data were processed and analysed using TopSpin 5.0.0 (Bruker). Free induction decays were zero-filled, apodized with exponential multiplication (line-broadening factor, LB = 1 Hz), Fourier-transformed and the resulting spectra were then phase corrected before baseline correction. The DSS methyl group resonance was set to 0 ppm. 2D ^1^H-^31^P correlation spectra were obtained using the standard Bruker na_hsqcetf3gpxy pulse sequence; employing cnst4 (J_PH_) of 12 Hz, spectral widths of 16.2 (^1^H) and 40 ppm (^31^P), 2048 (^1^H) and 256 complex (^31^P) points, transmitter offsets of 4.7 ppm (^1^H) and −5 ppm (^31^P), a relaxation delay of 1.5 s, and 32 scans per increment. The data were apodized with sine-squared bell window functions, zero-filled once, and Fourier-transformed.

### Human glioblastoma cell culture and IncuCyte analysis

Patient-derived cancer stem cells (GCGR-E27) were obtained from the Glioma Cellular Genetics Resource GCGR at the University of Edinburgh^74^ and maintained in DMEM/F-12 (D8437, Sigma) supplemented with Glucose (Sigma D8644), non-essential amino acids (Thermo Fisher, 11140-035), Penicillin-Streptomycin (Thermo Fisher, 15140-122), BSA (Thermo Fisher, 15260-037), 2-mercaptoethanol (Thermo Fisher, 31350-010), B27 (Thermo Fisher, 17504-044), N-2 (Thermo Fisher, 17502-048), EGF (Thermo Fisher, 315-09), FGF (Thermo Fisher, 100-18b) and Laminin (Sigma, 3446-005-01). Cells were split once per week.

For experiments, a choline deficient medium was prepared using a choline-free DMEM/F12 together with the supplements described above. The choline deficient medium was supplemented with 64 µM of the indicated compound: choline, 2-methylcholine or L-carnitine. 20,000 cells were seeded per well of a 24-well plate and cell confluency was measured over 5 days using an IncuCyte Live-Cell Analysis System (Sartorius). Cell viability was monitored by addition of Incucyte Caspase-3/7 Dye (4440, Sartorius) in the medium according to manufacturer instruction.

For lipidomics analysis, 0.2×10^6^ cells were seeded in 10cm dishes containing 12 mL of choline deficient medium supplemented with the indicated compound and cultured for 3 days before collection. Cells were rinsed twice with PBS, harvested using a cell scraper into 1.5 mL of PBS and collected in 2 mL Eppendorf tubes on ice. Cells were briefly pelleted, PBS was removed and 600µL of methanol/chloroform (1:2, v/v), vortexed and sonicated in water bath. After a brief centrifugation, the supernatant was collected in a new tube and dried in speed vac. The pellet was then re-extracted with 450 µL of methanol/water (2:1, v/v), spun for 10 min at 13000 rpm, before combining the supernatant and dry in speed vac. Extracts were resuspended in chloroform/methanol/water (1:3:3, v/v), and the apolar phase was collected. 10µL of EquiSPLASH (Avanti Polar Lipids, 330731) was added to each organic phase sample before drying under vacuum.

### AlphaFold3 structural modelling and analysis

Structural predictions were generated using AlphaFold3 installed locally and executed on NVIDIA A100 80 GB GPUs. Jobs were submitted through the Slurm workload manager using the official AlphaFold3 container with default inference parameters. Protein sequences for human γ-butyrobetaine hydroxylase (BBOX1, also called BBOX) and Drosophila CG10814 were supplied as protein chains in AlphaFold3 JSON input files. The catalytic iron cofactor was specified using the Protein Data Bank Chemical Component Dictionary (CCD) code FE. Ligand SMILES strings were obtained from PubChem for L-carnitine (CID 10917), γ-butyrobetaine (CID 725) and 2-oxoglutarate (CID 164533). Ligands were protonated at pH 7.4 using Open Babel version 3.1.1 prior to model generation. The resulting protonated SMILES strings were incorporated into AlphaFold3 JSON input files according to the AlphaFold3 ligand specification. The ligand representations used for modelling were: L-carnitine, C[N+](C)(C)C[C@@H](CC(=O)[O-])O; γ-butyrobetaine, C[N+](C)(C)CCCC(=O)[O-]; and 2-oxoglutarate, C(CC(=O)[O-])C(=O)C(=O)[O-]. To assess the robustness of the CG10814–L-carnitine prediction, a single AlphaFold3 input file containing CG10814, L-carnitine, 2-oxoglutarate and Fe²⁺ was evaluated using 100 independent random seeds. For each seed, AlphaFold3 generated five candidate models, resulting in a total of 500 structural predictions. Model quality was evaluated using the confidence metrics reported by AlphaFold3, including predicted local distance difference test (pLDDT), predicted aligned error (PAE), predicted template modelling score (pTM), interface predicted template modelling score (ipTM) and ranking score. The highest-ranked model was selected for downstream structural analyses. Additional AlphaFold3 predictions were generated for human BBOX1 and CG10814 in complex with Fe²⁺, 2-oxoglutarate and either γ-butyrobetaine or L-carnitine. Model confidence was assessed using pTM and ipTM scores. The BBOX1–γ-butyrobetaine model yielded pTM and ipTM values of 0.94 and 0.96, respectively, whereas the CG10814–γ-butyrobetaine model yielded pTM and ipTM values of 0.88 and 0.95. The BBOX1–L-carnitine model yielded pTM and ipTM values of 0.94 and 0.96, respectively. Structural superpositions, root-mean-square deviation (RMSD) calculations, active-site analyses and figure preparation were performed using PyMOL version 3.1 (Schrödinger LLC).

### Phylogenetic analysis of BBOX1 homologs

Protein sequences homologous to the single human γ-butyrobetaine hydroxylase (BBOX1) were retrieved from the NCBI RefSeq database and manually curated to include representative vertebrate, nematode and insect taxa. The dataset included the three *Drosophila melanogaster* BBOX-like proteins CG10814, CG14630 and CG5321 together with homologous proteins from selected Dipteran and non-Dipteran species. Protein sequences were aligned using MAFFT (v7.526)^75^ and manually inspected prior to phylogenetic reconstruction. A maximum-likelihood phylogeny was inferred using IQ-TREE3 (v. 3.1.3)^76^ with automatic substitution model selection (ModelFinder)^77^, 1,000 ultrafast bootstrap replicates and 1,000 SH-aLRT replicates. The resulting tree was rooted on the vertebrate BBOX1 clade containing *Homo sapiens* and *Danio rerio*. Bootstrap support values were visualized as node symbols, and the final tree was annotated using the Interactive Tree of Life (iTOL) web server (version 7, https://itol.embl.de/)^78^. Species names and sequence accession numbers are provided in **Supplementary Table 1**.

### Statistical Analysis

Each experiment was performed 3 times using egg collections from different days and at least two different batches of food. For larval weight measurements, the mean weight per condition was calculated for each independent experiment (from either individual larvae or groups of 3 larvae, as indicated in the figure legends), and statistical analysis was performed on these experiment-level means (n = 3 independent experiments). Single factor comparisons (diet) were made using one-way ANOVA followed by Dunnett’s test for multiple comparisons, comparing each experimental condition to the control (CD, unless otherwise stated in the figure legend). Two-factor comparisons (genotype*diet) were made using two-way ANOVA followed by post-hoc comparisons using estimated marginal means (emmeans package) with Dunnett-style adjustment for multiple comparisons, comparing each genotype to the control (indicated in figure legend), within each diet. Analyses were performed in GraphPad Prism (version 10) or R (version 4.5.2, www.r-project.org). Statistical significance was set at p < 0.05 and is indicated in figures as * p < 0.05, ** p < 0.01, *** p < 0.001. For pupariation rate experiments, the number of replicate vials (n) is indicated in the figure legends, and graphs display error bars representing mean +/-standard deviation (SD).

## Data availability

The raw data used to generate all graphs are provided in **Supplementary Table 3**. Bulk RNA sequencing data are deposited in the NCBI Gene Expression Omnibus (GEO) database under accession number GSE337494 with the Reviewer’s token qpuviwsgrjkfryl. LC-MS/MS data are deposited at MetaboLights with the accession number MTBLS15013 with the Reviewer’s token (mtbls_5604f76d-1433-412f-aadc-b2d9e7a64dc6) and link: https://www.ebi.ac.uk/metabolights/reviewer3e19e72f-e5c8-4675-95aa-00950af4b835

## Acknowledgements

We thank Joachim Kurth, Steve Murray, Hannah Shaw and Sasha Ruiz Herrera from the Crick *Drosophila* Facility for their help with embryo injections and fly husbandry and the Crick Media Preparation team for fly food. We acknowledge Paul Driscoll, Fernanda Texeira-Subtil, and the Crick Metabolomics STP for help with sample preparation, LC-MS/MS data acquisition and NMR analysis. We also acknowledge Deb Jackson, Monika Struebig, Marg Crawford and the Crick Genomics STP for their contributions to RNA sequencing and Irene Rodriguez-Hernandez and the Crick Bioinformatics and Biostatistics STP for help with its analysis. We are also grateful to the Bloomington Drosophila Stock Center (NIH P40OD018537), the Vienna Drosophila Resource Center (VDRC), the Kyoto Drosophila Stock Center, Jean-Paul Vincent and the late Suzanne Eaton for fly stocks. We thank the Gould laboratory and James DiFrisco for critical feedback.

## Author Contributions

Conceptualization V.G., A.P.G

Data Curation V.G.

Formal Analysis V.G.,

Funding Acquisition V.G., A.P.G.

Investigation V.G., S.S., G.M., A.B, C.A., A.H., R.P.

Methodology V.G., G.M, C.A.

Project Administration V.G., A.P.G.

Supervision A.P.G., R.P.

Visualization V.G., G.M., A.B.

Original Draft V.G., A.P.G., G.M., R.P.

Review and Editing V.G., S.S., G.M., A.B, C.A., A.H., R.P., A.P.G.

## Abbreviations

Ach: acetylcholine
AMeCh: acetyl-2-methylcholine/acetyl-β-methylcholine
BA: betaine aldehyde
D-Car: D-carnitine
L-Car: L-carnitine
CD: choline-deficient diet
CDP-Cho: cytidine 5′-diphosphocholine
Cho: choline
DHC: 3-dehydrocarnitine / 3-oxo-4-(trimethylazaniumyl)butanoate
Etn: ethanolamine
GB: glycine-betaine
GPC: glycerophosphocholine
MeCho: 2-methylcholine / β-methylcholine PC phosphatidylcholine
pCho: phosphocholine
PE: phosphatidylethanolamine
pEtn: phosphoethanolamine
PDME: phosphatidyl-N,N-dimethylethanolamine
PMC: phosphatidyl-2-methylcholine / phosphatidyl-β-methylcholine
PMME: phosphatidyl-N-methylethanolamine
QAC: quaternary ammonium compound
TMA: Trimethylammonium / Trimethylazanium
TMAA: N,N,N-trimethylaminoacetone / Acetonyltrimethylammonium
TML: Trimethyllysine

