## Supplemental Figures for "Carnitine dioxygenase enables dietary and metabolic flexibility"

### Extended Figure 1

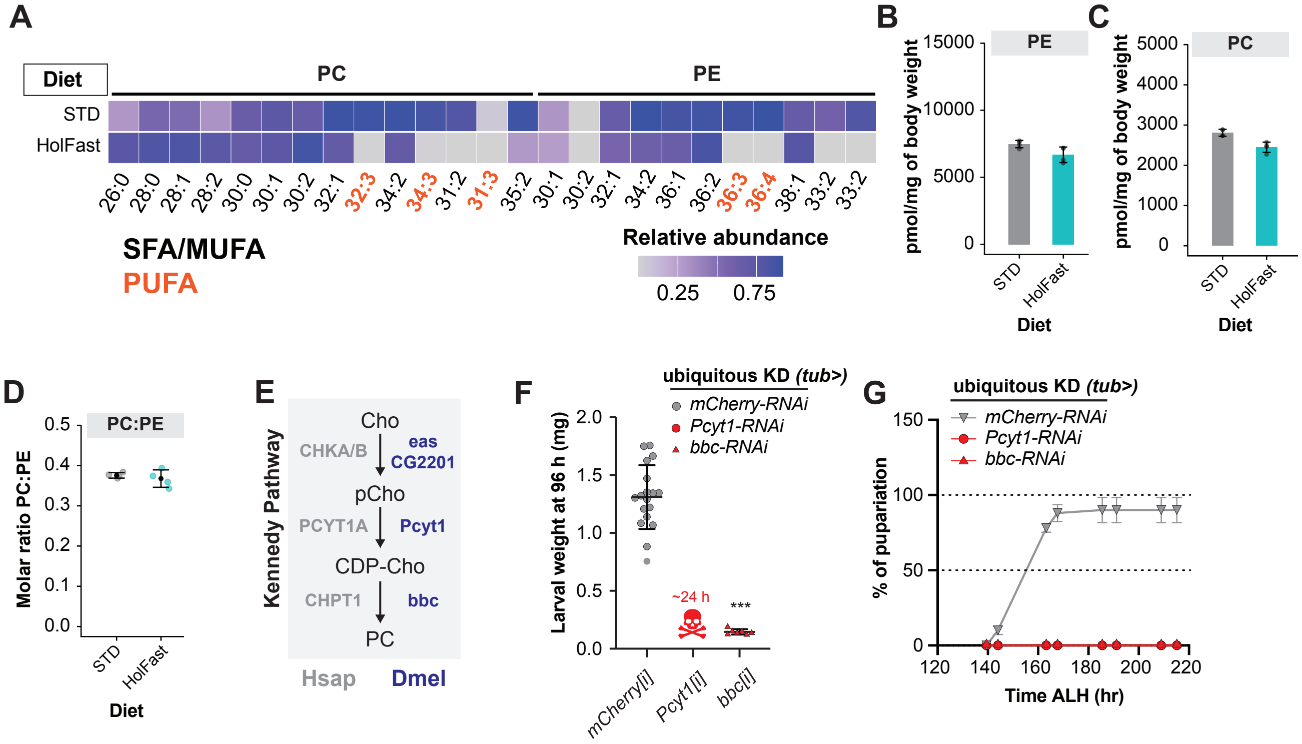

### Extended Figure 2

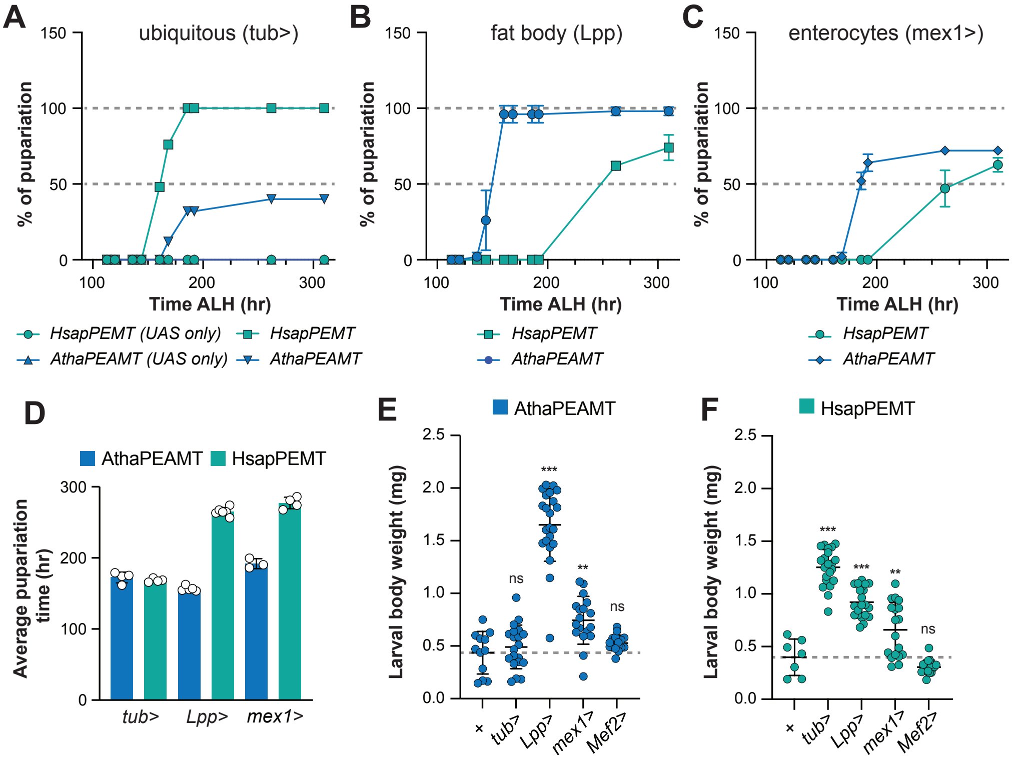

### Extended Figure 3

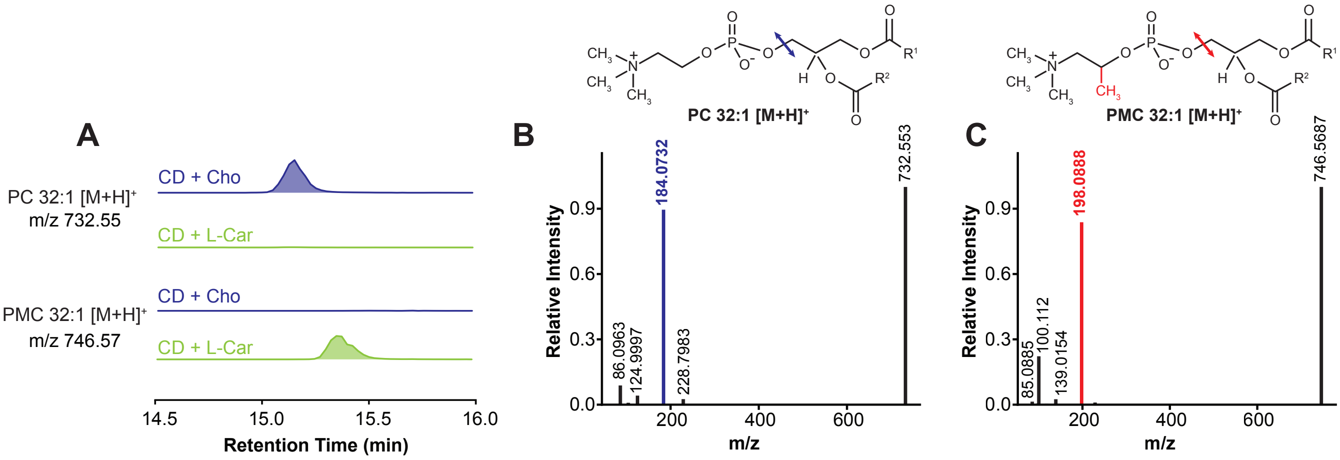

### Extended Figure 4

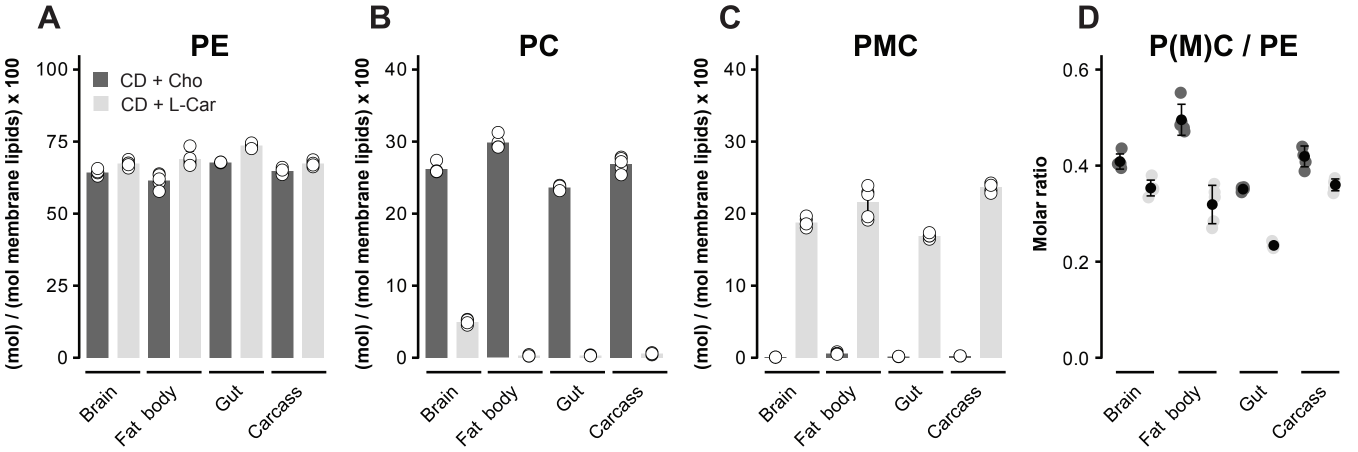

### Extended Figure 5

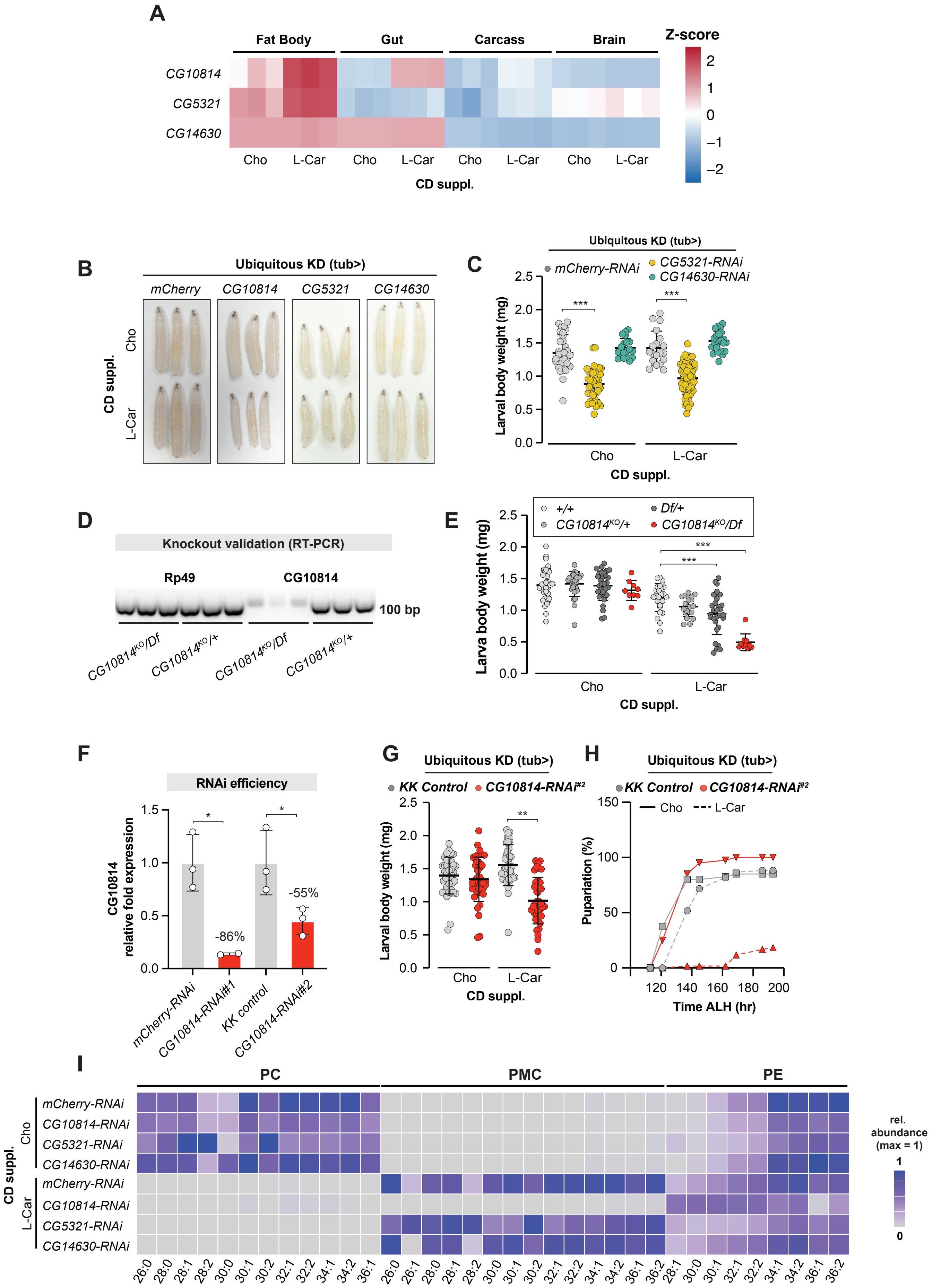

### Extended Figure 6

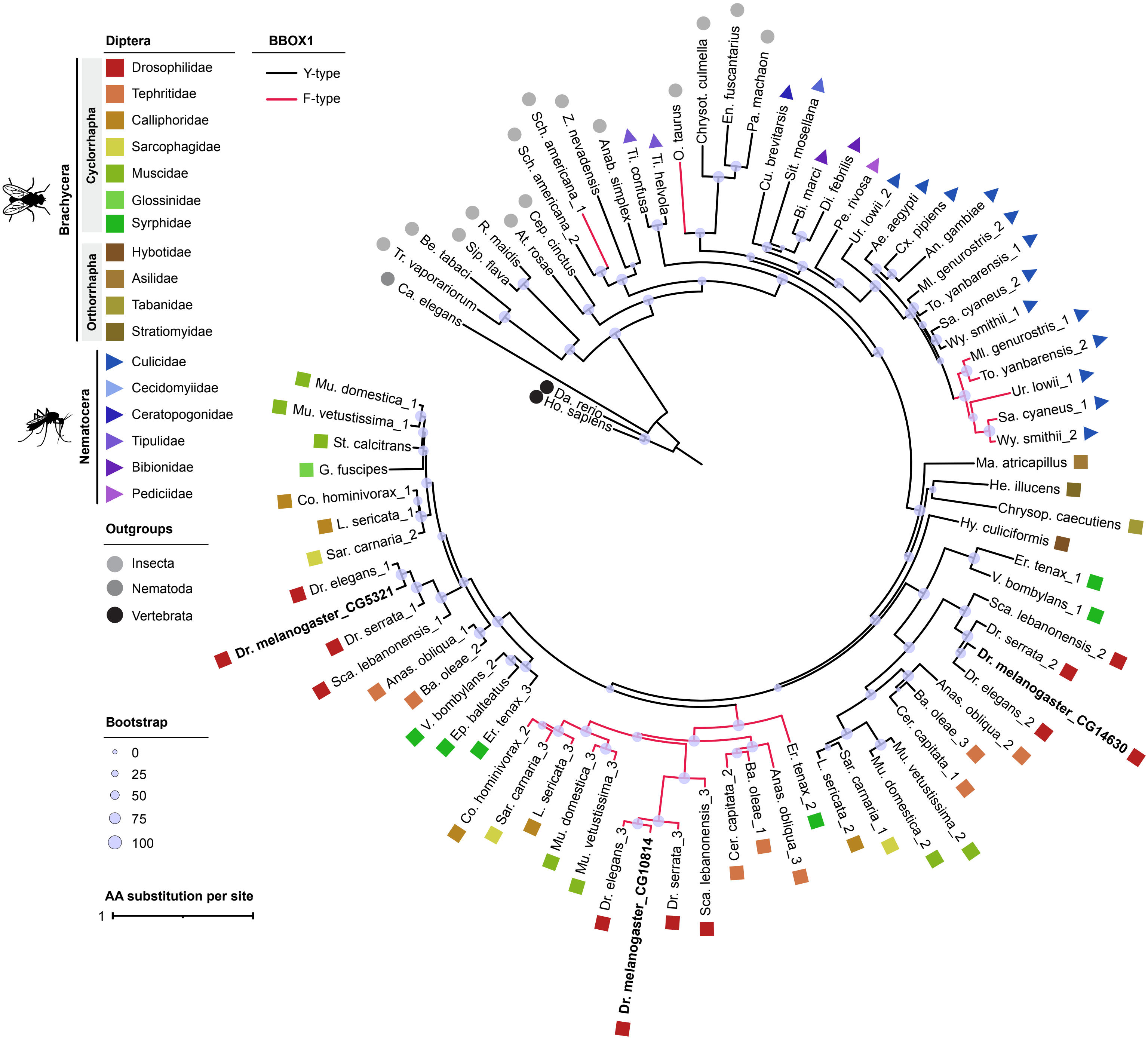

### Extended Figure 7

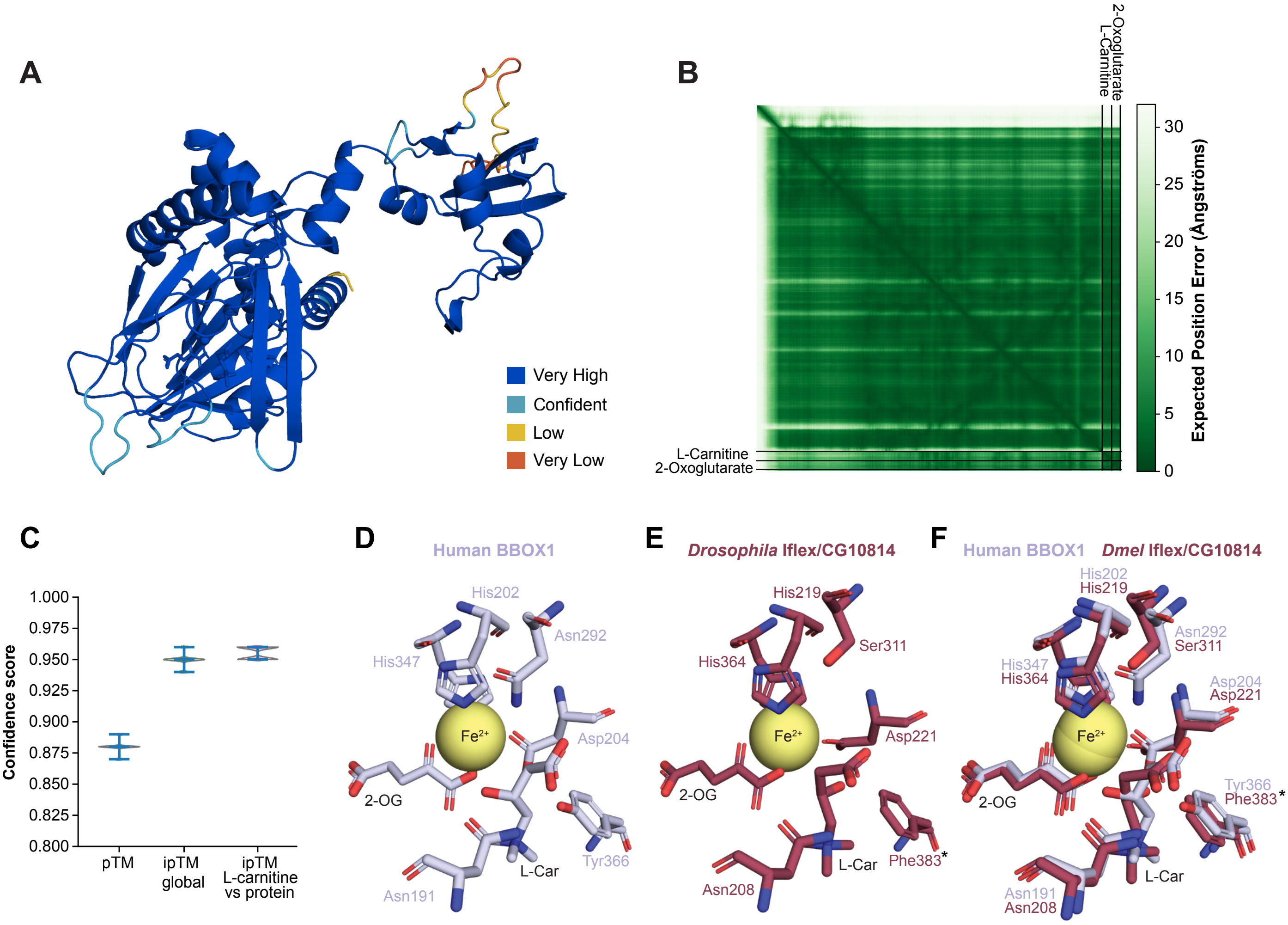

### Extended Figure 8

**A**

#### Standards ($^1H$ NMR)

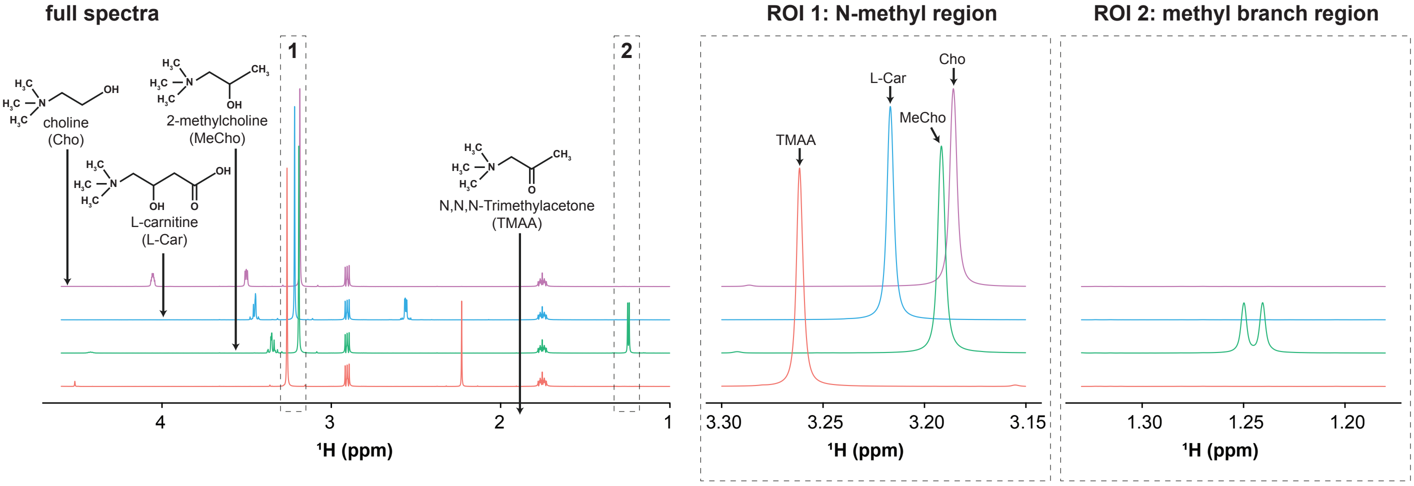


#### Larval hemolymph ($^1H$ NMR)

**B**

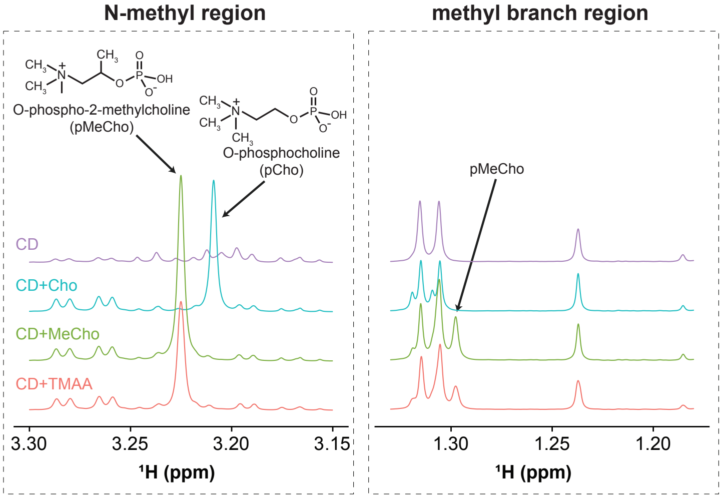


**C**

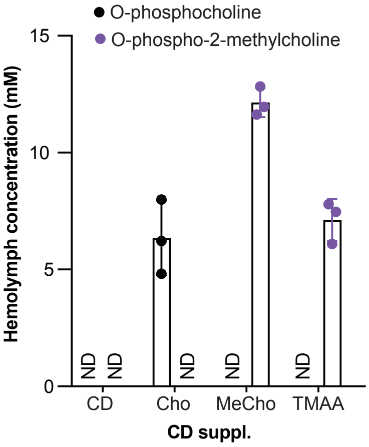


#### Larval hemolymph ($^{31}P$-$^1H$ 2D NMR)

**D**

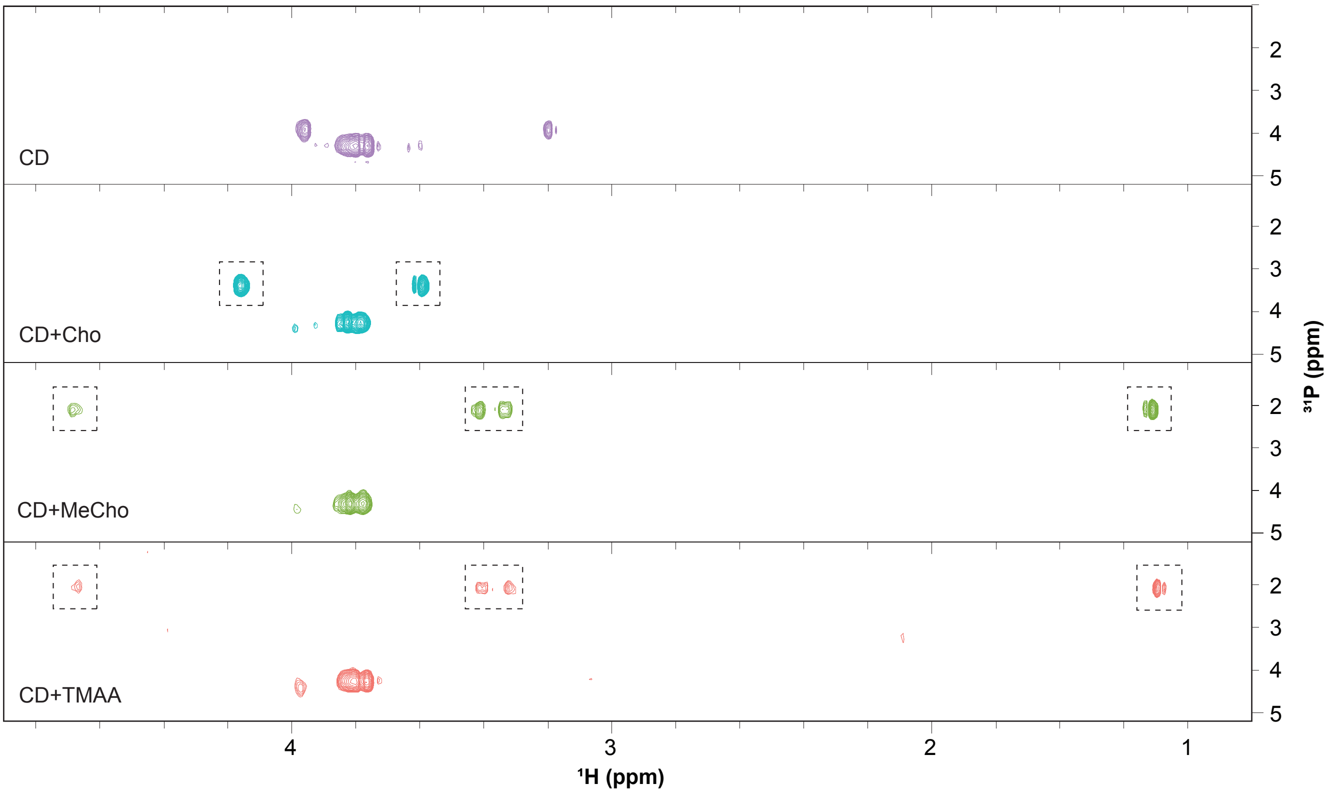

### Extended Data Figure Legends

#### Extended Figure 1: Lipidome comparison between larvae reared on yeast-based or HolFast diets

**A**. Heatmap of the relative abundance of phosphatidylethanolamine (PE) and phosphatidylcholine (PC) species in larvae reared on standard yeast-based diet (STD) or HolFast. HolFast contains lower levels of PUFA containing phospholipids than STD.

**B-C**. Absolute abundance of PE (B) and PC (C) in larvae reared on the indicated diets. Data are expressed as pmol per mg of body weight.

**D**. Molar PC-to-PE ratio in larvae reared on the indicated diets, showing that HolFast diet sustains PC-to-PE ratio comparable to the standard yeast-based diet (STD).

**E**. Schematic representation of the three-step Kennedy pathway for phosphatidylcholine synthesis from free choline. Human genes are shown in grey and Drosophila homologs in blue.

**F**. Body weight of third-instar larvae ubiquitously expressing RNAi targeting mCherry (control), the Drosophila choline-phosphate cytidyltransferase homolog Pcyt1, or the choline phosphotransferase homolog bbc, and reared on HolFast. Bars represent mean ± SD and each data point represents a single individual.

**G.** Pupariation rate of larvae ubiquitously expressing RNAi targeting mCherry, Pcyt1, or bbc and reared on HolFast.

#### Extended Figure 2: Tissue-specific PE(A)MT expression can promote larval growth and development

**A-C.** Pupariation rate of larvae expressing either *Arabidopsis thaliana* PEAMT (AthaPEAMT, blue) or Human PEMT (HsapPEMT, green) under ubiquitous control (*tub-GAL4*; A), or tissue-specific control in the fat body (*Lpp-GAL4*; B), or the gut (*mex1-GAL4*; C).

**D.** Average pupariation time of larvae expressing either AthaPEAMT (blue) or HsapPEMT (green) under ubiquitous control (*tub-GAL4*), or tissue-specific control in the fat body (*Lpp-GAL4*), or the gut (*mex1-GAL4*).

**E-F.** Body weight of late third-instar larvae expressing AthaPEAMT (**E**, blue) or HsapPEMT (**F**, green) under ubiquitous control (tub-GAL4) or tissue-specific control in the fat body (Lpp-GAL4), gut (mex1-GAL4) or muscles (Mef2-GAL4). Bars represent mean ± SD and each data point represents a single individual. *** $p < 0.001$, ** $p<0.01$ by one-way ANOVA, followed by Dunnett's test vs. control (+).

#### Extended Figure 3: Identification of 2-methylcholine phospholipids (PMCs) in L-carnitine fed larvae

**A.** Representative LCMS chromatogram depicting intensity and retention time of *m/z 732.55* and *746.57* corresponding respectively to PC(32:1) and PMC(32:1). Track color indicates the origin sample:

blue for larvae fed choline-deficient diet (CD) supplemented with choline and red for larvae fed CD supplemented with L-carnitine.

**B.** Representative positive polarity MS/MS spectra of *m/z 732.55* corresponding to PC(32:1) detected in larvae fed choline supplemented CD. The chemical structure depicts PC and positive-ion mode headgroup fragment (blue arrow), also indicated in blue in the spectra.

**C.** Representative positive polarity MS/MS spectra of *m/z 746.57* expected for PMC(32:1) was detected in larvae fed L-carnitine supplemented CD. The chemical structure depicts PMC and the expected positive-ion mode headgroup fragment (red arrow), also indicated in red in the spectra.

#### Extended Figure 4: Tissue-specific lipidomics of larvae reared on choline versus carnitine diets

**A-C.** Relative PE (A), PC (B) and PMC (C) abundance in single tissue including the brain, fat body, gut and carcasses of larvae reared on a choline-deficient diet supplemented with choline (CD + Cho) or L-carnitine (CD + L-Car) (n=4 per tissue per diet).

**D.** Molar P(M)C-to-PE ratio in single tissue including the brain, fat body, gut and carcasses of larvae reared on the indicated diet (n=4 per tissue per diet).

#### Extended Figure 5: Expression and function of the three BBOX1 orthologues in *D. melanogaster*

**A.** Heatmap of *Drosophila* BBOX1 homologs expression levels in the indicated tissues of larvae reared on choline-deficient diet supplemented with choline (Cho) or L-carnitine (L-Car).

**B.** Representative brightfield images of third-instar male larvae at 110 hr ALH reared on the indicated diets and ubiquitously expressing RNAi against *mCherry* (control), or the three BBOX1 homologs *CG10814* (*TRiP.HM05043*), *CG5321* or *CG14630*. Scale bar: 1 mm.

**C.** Weights of larvae reared on choline-deficient diet supplemented with choline (Cho) or L-carnitine (L-Car) ubiquitously expressing RNAi targeting *mCherry* (control, grey), *CG5321* (yellow) or *CG14630* (green). Bars represent mean ± SD and each data point represents a single individual. *** corresponds to $p < 0.001$ by two-way ANOVA, followed by post-hoc comparisons (target vs. *mCherry-RNAi* within each diet) by emmeans with Dunnett-style adjustment.

D. RT-PCR depicting expression of *Rp49* (control) and *CG10814* in heterozygous flies ($CG10814^{KO}/+$) or hemizygous ($CG10814^{KO}/Df$) and reared on L-Car.

E. Body weights of iso31 (+/+), heterozygous ($CG10814^{KO}/+$ or *Df*/+) or hemizygous ($CG10814^{KO}/Df$) larvae reared on choline-deficient diet supplemented with choline (Cho) or L-carnitine (L-Car). Bars represent mean ± SD and each data point represents a single individual. *** corresponds to $p < 0.001$ by two-way ANOVA, followed by post-hoc comparisons (*CG10814-RNAi* vs. *mCherry-RNAi* within each diet) by emmeans with Dunnett-style adjustment.

**F.** Relative levels of *CG10814* mRNA in third-instar larvae reared on a choline-deficient diet supplemented with L-carnitine and ubiquitously expressing either one of two non-overlapping *CG10814* RNAi sequences, *RNAi#1* (*TRiP.HM05043*) or *RNAi#2* (*KK110144*), or their respective controls. Expression levels were normalized to *Rp49* and expressed relative to the corresponding control (n = 2-3). Bars represent mean ± SD and * $p<0.05$ by one-tailed Welch's *t*-test.

**G.** Body weights of larvae ubiquitously expressing a KK control line (*40D-UAS*, grey) or RNAi targeting *CG10814* (KK110144, red) and reared on choline-deficient diet supplemented with choline (Cho) or L-carnitine (L-Car). Bars represent mean ± SD and each data point represents a single individual. Statistics were performed on the mean of three independent experiments. ** corresponds to $p < 0.01$ by two-way ANOVA, followed by post-hoc comparisons (*CG10814-RNAi* vs. *KK Control* within each diet) by emmeans with Dunnett-style adjustment.

**H.** Pupariation (%) timecourse of larvae ubiquitously expressing either a KK control line (*40D-UAS*, grey) or RNAi targeting *CG10814* (*KK110144*, red) and reared on choline-deficient diet supplemented with choline (Cho) or L-carnitine (L-Car).

**I.** Heatmap of relative abundances of phosphatidyl-2-methylcholine (PMC), phosphatidylcholine (PC) and phosphatidylethanolamine (PE) species in larvae ubiquitously expressing RNAi targeting mCherry (control), *CG10814/iflex, CG14630* or *CG5321* and reared on a choline-deficient diet (CD) supplemented with either choline (Cho) or L-carnitine (L-Car). For each lipid, the mean abundances of four biological replicates were normalized to the maximum observed value for that species (scale: 0–1).

#### Extended Figure 6: Phylogeny of insect BBOX1 homologs

Rooted maximum-likelihood phylogeny of selected BBOX1-like proteins. The tree was rooted on the vertebrate BBOX1 clade containing *Homo sapiens* and *Danio rerio*. Bootstrap support values are represented by node size. *Drosophila melanogaster* CG10814, CG14630 and CG5321 are highlighted in bold. Species and families belonging to Brachycera (squares), Nematocera (triangles) and outgroups (gray circles) are indicated. The presence of the phenylalanine (F-type, red branches) or tyrosine (Y-type, black branches) in the substrate binding pocket of BBOX1 homologs is indicated. Species names and sequence accession numbers are provided in **Supplementary Table 1**.

#### Extended Figure 7: Validation of the AlphaFold3 predicted structure of Iflex and its substrates

**A.** Best AlphaFold3 prediction of Iflex/CG10814 in complex with $Fe^{2+}$, 2-oxoglutarate, and L-carnitine, coloured by Predicted Local Distance Difference Test (pLDDT) confidence score. The displayed model corresponds to seed 43, sample 0, with predicted Template Modeling (pTM) = 0.89 and global interface predicted Template Modeling score (ipTM) = 0.96.

**B.** Predicted aligned error (PAE) matrix of the selected Iflex/CG10814 model.

**C.** Distribution of pTM, global ipTM (confidence in all intermolecular interfaces) and protein–L-carnitine ipTM (confidence in the protein-L-carnitine interface) values across 500 AlphaFold3 models were generated from 100 independent random seeds.

D. Active sites of human BBOX1 modelled with L-carnitine, $Fe^{2+}$ and 2-oxoglutarate (2-OG).

E. Active sites of *Drosophila* Iflex/CG108414 modelled with L-carnitine, $Fe^{2+}$ and 2-oxoglutarate (2-OG).

F. Superposition of the active sites of Iflex/CG10814 (raspberry) and human BBOX1 (pale blue) modelled with L-carnitine, $Fe^{2+}$ and 2-oxoglutarate (2-OG).

#### Extended Figure 8: NMR spectra of 2-methylcholine, 3-dehydrocarnitine, N,N,N-trimethylaminoacetone and O-phospho-derivatives

**A.** One dimensional $^{1}H$ NMR spectra of the indicated pure standards in $H_2O$: choline (Cho, purple), L-carnitine (L-Car, blue), 2-methylcholine (MeCho, dark green) and N,N,N-trimethylaminoacetone (TMAA, red). Regions of interest (ROI) are indicated with grey boxes. ROI 1 represents the $^{1}H$ methyl group signal corresponding to the trimethylated ammine group, demonstrating small chemical shift differences depending on the compound. ROI 2 represents a unique feature of the methyl group of 2-methylcholine. †peaks from sodium 2,2-dimethyl 2-silapentane-5-sulfonate (DSS), the internal chemical shift standard.

**B.** $^{1}H$ NMR spectra of the N-methyl region and of the region overlapping the methyl group of 2-methylcholine from hemolymph extracted from late third-instar larvae reared on a choline-deficient diet (CD) supplemented with the indicated compound. Note that the phosphorylation of choline and 2-methylcholine shifts the chemical shifts of the features compared with pure (non-phospho) standards depicted in A.

**C**. Quantifications of hemolymph concentrations of O-phosphocholine (black circles) and O-phospho-2-methylcholine (purple circles). n=3 independent samples. ND: not detected.

**D.** Two-dimensional $^{1}H$-$^{31}P$ NMR correlation spectra of hemolymph extracted from late third-instar larvae reared on a choline-deficient diet (CD) supplemented with the indicated compound. Importantly, features associated with choline and 2-methylcholine in the $^{1}H$ 1D spectrum show strong correlations to a $^{31}P$ signal (dotted squares) therefore validating the presence of O-phosphocholine and O-phospho-2-methylcholine compounds in hemolymph.

#### Supplementary Movie 1

3D animation of the superposition of the AlphaFold3 model of Iflex/CG10814 (raspberry) and the human BBOX1 crystal structure (PDB: 3MS5, pale blue), modelled with γ-butyrobetaine (γ-BB), $Fe^{2+}$ (yellow) and 2-oxoglutarate (2-OG).

#### Supplementary Movie 2

3D animation of the superposition of the AlphaFold3 model of Iflex/CG10814 (raspberry) and the human BBOX1 crystal structure (PDB: 3MS5, pale blue), modelled with L-carnitine (L-Car), $Fe^{2+}$ (yellow) and 2-oxoglutarate (2-OG).
